# CerS3 is important for CD4+ T cell function

**DOI:** 10.64898/2026.12.15.774105

**Authors:** Jennifer C. Hartel, Karin Schilling, Kerstin Birod, Nadine Merz, Lisa Hahnefeld, Pia V. Wagner, Dominique Thomas, Robert Gurke, Parviz Ghezellou, Ilka Wittig, Roger Sandhoff, Luisa Volk, Dagmar Meyer zu Heringdorf, Blerina Aliraj, Margarete Mijatovic, Megan Palmer, Fiona Sailer-Zey, Bernhard Brüne, Andreas Weigert, Gerd Geisslinger, Sabine Grösch

**Author notes:** Corresponding author: Sabine Grösch, Goethe University Frankfurt, Faculty of Medicine, Institute of Clinical Pharmacology, Theodor-Stern Kai, 7, House 74, 60590 Frankfurt/Main, Germany.

## Abstract

CD4^+^ T cells are main drivers of inflammatory diseases. Their migration and activation depend on membrane receptors, localized in specific membrane microdomains, containing sphingolipids. Here, we demonstrate that in human colon tissue from colitis patients, ceramide synthase 3 (CerS3) is upregulated in activated CD4^+^ and CD4^+^/CD8^+^ T cells. Mechanistically we show that CerS3 in CD4^+^ T cells promotes activation and migration. Downregulation of CerS3 in CD4^+^ T cells alters the sphingolipid composition of membranes, preventing the translocation of the T cell receptor (TCR) into membrane microdomains and thereby inhibiting downstream signaling pathways. This is accompanied by reduced release of pro-inflammatory cytokines. CerS3 depletion decreases membrane expression of sphingosine-1-phosphate receptor 1 (S1P1) and integrins, thereby limiting T-cell migration. Accordingly, CerS3-depleted CD4+ T cells show reduced migration into inflamed colon tissue in an organ-on-chip model. Furthermore, T-cell-specific CerS3 knockout reduces disease severity in DSS-induced colitis, accompanied by T-cell accumulation in lymph nodes and reduced blood levels. These findings identify CerS3 as a key regulator of T-cell activation and migration and a potential therapeutic target for inflammatory diseases.

**Significance Statement:** Many patients with colitis and other T-cell-driven inflammatory diseases still cannot be treated satisfactorily. Even new biologicals do not act exclusively at sites of inflammation, and some are associated with significant side effects. This study uncovers CerS3 as a critical metabolic gatekeeper in CD4+ T cells. We demonstrate that CerS3 is upregulated in activated CD4+ and CD4+/CD8+ T cells in the colon tissue of colitis patients. Diminishing CerS3 prevents TCR microdomain assembly, blocks S1P1- and integrin-dependent migration, and impedes pathogenic T cell accumulation in the gut. Depletion of CerS3 in T cells prevents severe DSS induced colitis in mice. CerS3 may therefore be a promising therapeutic target for T cell–mediated inflammatory diseases.

## Introduction

T cells play a key role in the adaptive immune system by recognizing foreign antigens presented by antigen-presenting cells (APCs), including dendritic cells (DCs), macrophages and tumor cells. Due to this connection T cells play a vital role in controlling infections. CD4^+^ and CD8^+^ T cells are responsible for the development and persistence of chronic inflammatory bowel diseases (IBD), such as ulcerative colitis (UC) or Crohn’s disease (CD) (Li *et al*, 2024). In inflamed colon regions of UC activated CD4^+^ and double-positive (DP) CD4^+^/CD8^+^ T cells are highly abundant (Das *et al*, 2003; Maul *et al*, 2005). UC involves the continuous migration of immune cells to inflammatory sites with a pathologically augmented immune response (Tatiya-Aphiradee *et al*, 2018). This is driven by the enhanced migration and release of pro-inflammatory cytokines by T cells, which are one of the main targets of current treatments (Neurath, 2024). Specifically, the contribution of T helper (Th) cells to inflammatory processes is marked by the production and release of pro-inflammatory cytokines such as IFN-γ, TNF-α, IL-6 and IL-17, which modulate other immune cell functions (Nakase *et al*, 2022; Ungaro *et al*, 2017). Treatment options include antimetabolites, amino salicylates, and biologics targeting cytokines, as well as small molecules that target sphingosine 1 phosphate (S1P) receptors, or the Jak-STAT pathway (Neurath, 2019; Singh *et al*, 2024).

T cell activation is mediated by the T cell receptor (TCR), which forms a multiprotein complex located in specialized membrane micro-domains also called “lipid rafts”(Sedwick & Altman, 2002). The TCR signaling cascade is initiated by the phosphorylation of immunoreceptor tyrosine-containing activation motifs (ITAMs) on the cytoplasmic domain of the TCR by the tyrosine kinase LCK (Courtney *et al*, 2018), followed by Zap70 phosphorylation and the translocation of transcription factors such as NFAT1, NFκB and AP1 to the nucleus, promoting T cell differentiation, proliferation and cytokine release. S1P receptor 1 (S1P1) and integrins are also located in specialized membrane micro-domains and are required for T cell migration (Eich *et al*, 2016; Lietha & Izard, 2020; Thangada *et al*, 2010). Membrane micro-domains consist of a specific lipid composition, enriched in cholesterol and sphingolipids (Dinic *et al*, 2015). The presence of glycosphingolipids in these micro-domains is particularly important for S1P1 and integrin signaling(Badawy *et al*, 2018; Cartier & Hla, 2019; Lietha & Izard, 2020).

Sphingolipids are important membrane components that differ in their chain length and headgroups. They act as second messengers in signaling cascades, influencing various physiological and pathophysiological processes (Hannun & Obeid, 2008). Sphingolipids are also important for the functionality of different immune cells (Hartel *et al*, 2022; Lee *et al*, 2023). Ceramides (Cer) are precursors of complex glycosphingolipids that are incorporated into membrane micro-domains. The *de novo* formation of Cer is catalyzed by six mammalian ceramide synthases (CerS1–6) with specificities for acyl-CoA substrates differing in chain length (Hannun & Obeid, 2018). In preliminary work, we showed that sphingolipids are disease-dependently regulated in inflamed colon tissue (Bazarganipour *et al*, 2019). CerS3 is the least studied of the six CerS enzymes. CerS3 is constitutively expressed in only a few tissues, but it may be upregulated following stimulation (Mizutani *et al*, 2006). Consequently, the impact of CerS3 on cellular mechanisms has been underrated thus far. CerS3 generates ultra-long-chain Cer (C_22-36_), which contributes to the skin barrier, but CerS3 will also accept C_18:0_, C_22:0_ or C_24:0_ CoA as a substrate (Jennemann *et al*, 2012). Here we elucidated the important role of CerS3 for CD4^+^ T cells functions and how CerS3 affects the pathology of UC.

## Results

### CerS3 expression in immune cells of human inflamed colon tissue

The expression and function of CerS3 in colon tissue infiltrating immune cells is not known. Therefore, we co-stained CerS3 with different immune cell markers in tissue sections of human colon, derived from UC patients and normal human colon using high-throughput multispectral imaging. In inflamed tissue the amount of CerS3 positive CD4^+^ T cells was significantly increased, whereas the amount of CerS3 positive CD8^+^ and CD4^+^/CD8^+^ T cells significantly decreased relative to control tissue (Fig. 1A). To investigate the status of these T cells we detected CD69, which is not only a marker for T cell activation but also a marker for tissue-resident memory T cells (T_RM_) (Kumar *et al*, 2017) and CD62L as a marker for naive T cells. After activation of naïve T cells, CD69 increases rapidly and could be detected after 2-3 hours (Cibrian & Sanchez-Madrid, 2017), resulting in the transient co-expression of CD62L and CD69 (Parsa *et al*, 2026). CerS3 was especially highly expressed in recently activated CD4^+^/CD69^+^/CD62L^+^ and CD4^+^/CD8^+^/CD62L^+^/CD69^+^ T cells in colitis tissue but significantly less expressed in CD8^+^/CD62L^+^/CD69^+^ T cells in control tissue (Figure 1B). CerS3 expression was also significantly higher in tissue-resident memory CD4^+^/CD69^+^ T cells in colon tissue of colitis patients in comparison to control tissue, whereas CD8^+^/CD69^+^ and CD4^+^/CD8^+^/CD69^+^ T_RM_ show significantly lower CerS3 expression (Fig. 1C). In control and colon tissue from colitis patients about 50% of CD4^+^/CD25^+^ T cells express CerS3 (Fig S1A) whereas 80% of all CD4^+^/CD25^+^/FOXP3^+^ Tregs are CerS3 positive (Fig S1A). B-cells, tissue-resident macrophages (TRMs) as well as tissue-infiltrating macrophages (TIMs) showed no statistically significant differences in the amount or the expression of CerS3 in colon tissue of control versus colitis patients (Fig S1B). These data indicate that CerS3 expression is upregulated in activated CD4^+^ and CD4^+^/CD8^+^ T cells and decreased in activated CD8^+^ T cells in control and inflamed colon tissue.

**Figure 1.**
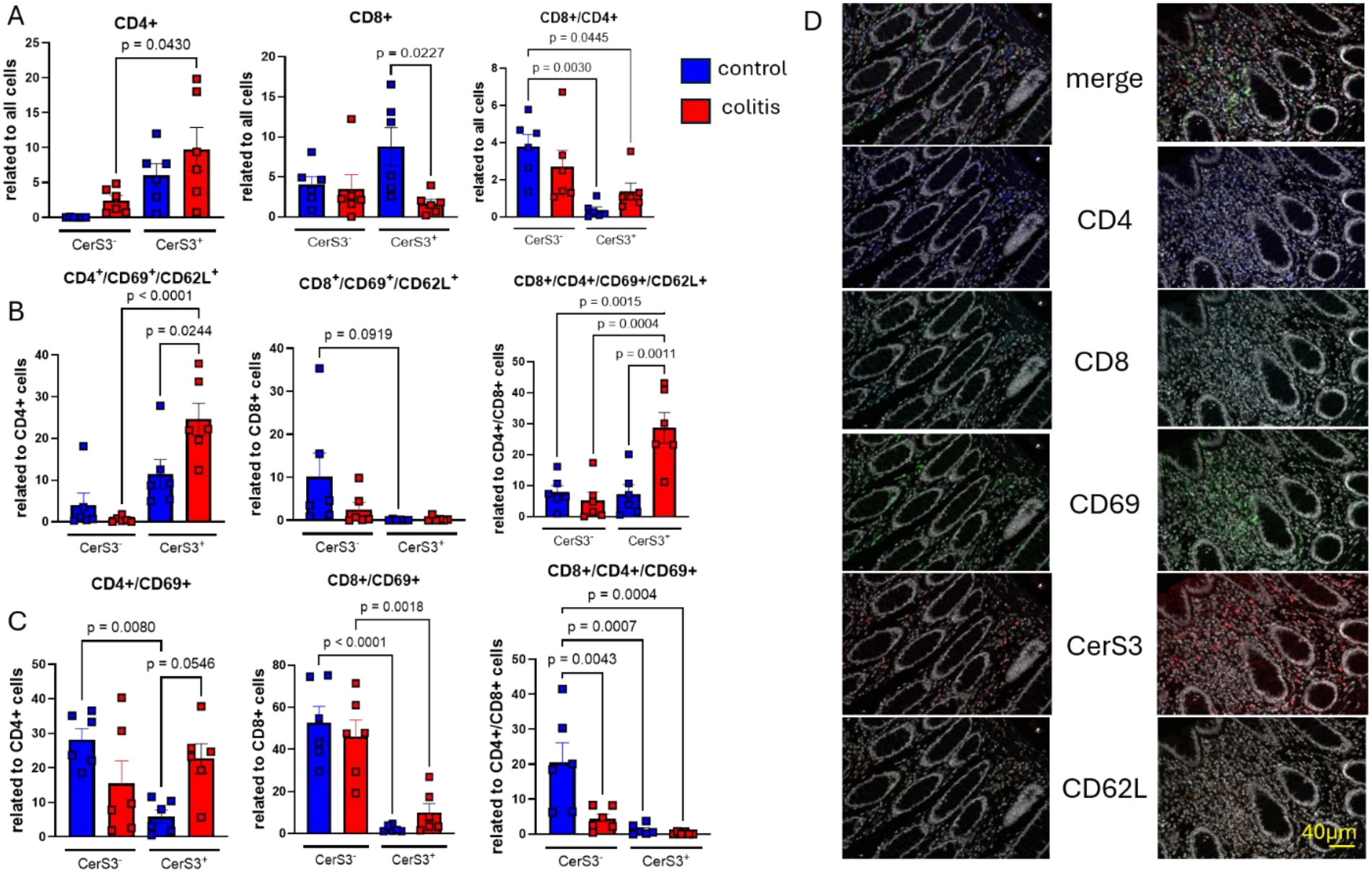
T lymphocyte subpolulations in control and colon tissue from CU patients. A) CD4^+^, CD8^+^, CD4^+^/CD8^+^ T cells in colon tissue sections from control or colitis patients (TMA) related to all counted cells in these sections. B) CerS3 expression in recently activated CD4^+^/CD69^+^/CD62L, CD8^+^ /CD62L^+^/CD69^+^ and CD4^+^/CD8^+^/CD62L^+^/CD69^+^ T cells in colon sections of control and colitis patients. C) CerS3 expression in CD4^+^/CD69^+^, CD8^+^/CD69^+^ and CD4^+^/CD8^+^/CD69^+^ T cells in colon tissue of control and colitis patients. D) Representative immunofluorescence images from a control (left panel) and colitis (right panel) colon section. T cell markers are stained as follow: CD4 (blue), CD8 (turquoise), CD69 (green), CerS3 (red), CD62L (orange), and nuclei were counterstained with DAPI (white). The merged pictures show the co-localization of different markers. The images were analyzed using the Vectra Polaris system (Akoya Biosciences, Menlo Park, CA). Fluorescent scans were analyzed with the Halo software (Indica Labs, Corrales, NM) using the Highplex FL, TA, Classifier. Data are means ± SEM. Statistical significance was determined by one-way ANOVA. P values are shown as numbers.

### *CerS3* expression is regulated upon activation of T cells

CerS3 is a central enzyme in the *de novo* sphingolipid synthesis pathway. Until now not much is known about the role of CerS3 in T cells. To investigate the differential CerS3 expression between CD4^+^ and CD8^+^ T cells, we quantified expression of CerS1-6 in activated and non-activated human primary CD4+ and CD8+ T cells (Fig. S2A/B). In CD4^+^ T cells CerS1-6 expression increased after stimulation of cells with IL2/CD2/CD3/CD28 beads, whereas in CD8^+^ T cells CerS1 and CerS3 decreased. To analyze the impact of CerS3 on CD4^+^ T cells, we downregulated or overexpressed CerS3 in CD4^+^ Jurkat T cells or primary CD4^+^ T cells and assessed the influence of CerS3 on the sphingolipid composition by LC-MS/MS. The transduction of Jurkat T cells with *CerS3*-specific shRNA, or the downregulation of *CerS3* in primary human CD4^+^ T cells using *CerS3* siRNA, reduced the amount of *CerS3* mRNA and CerS3 protein compared to control treatments (Fig. 2A,B; Fig. S2C). In unstimulated Jurkat T cells, the downregulation of *CerS3* increased the expression of *CerS1* and decreased the expression of *CerS5* and *CerS6* (Fig. 2A). However, the overexpression of *CerS3-myc* cDNA caused a >25-fold increase in the level of *CerS3* mRNA in unstimulated and activated Jurkat T cells, and compensatory reduced *CerS5* expression (Fig. 2C, Fig. S2).

**Figure 2.**
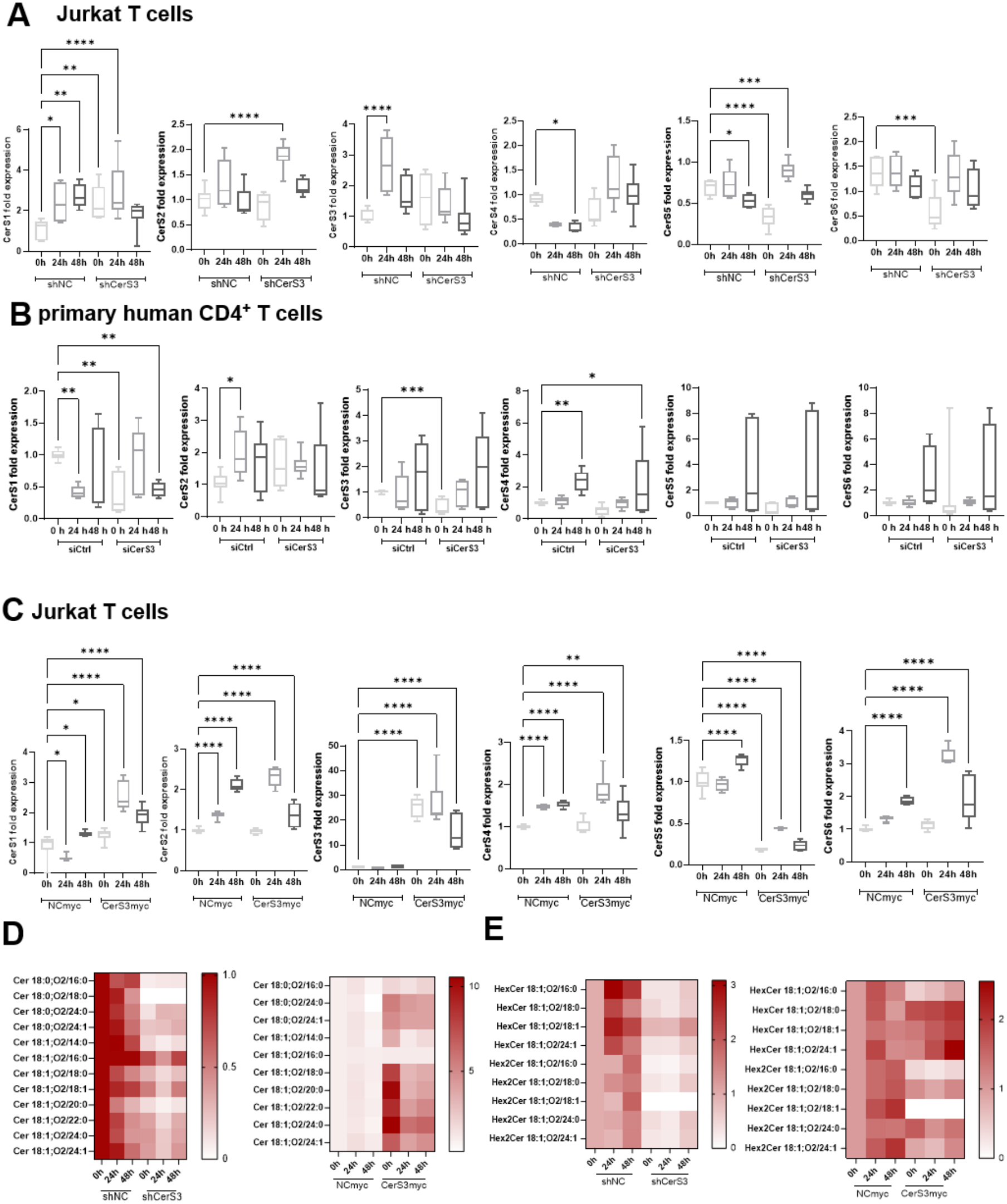
**CerS mRNA expression in CD4+ T cells and the sphingolipid profile of Jurkat T cells with reduced or overexpressing CerS3**. Jurkat T cells (shCerS3 and shNC) and primary human T cells were stimulated for 24 and 48 h with CD2/3/28 activation beads and IL-2. A) Expression of CerS1–6 mRNA in Jurkat T cells either transduced with CerS3 shRNA (shCerS3) or control shRNA (shNC). B) Expression of CerS1–6 mRNA in primary CD4+ T cells isolated from buffy coats and transfected with CerS3-specific siRNA (siCerS3) or control siRNA (siCtrl). C) Expression of CerS1–6 mRNA in CerS3-overexpressing (CerS3myc) and control (NCmyc) Jurkat T cells. D) Relative Ceramide (Cer; 18:1;O2) and dihydro-Cer (dhCer 18:0;O2) levels in CerS3-knockdown and CerS3-overexpressing Jurkat T cells compared to unstimulated control. E) Relative glucosyl-(Hex-) and lactosyl-(Hex2-) Cer levels compared to unstimulated control in shNC, shCerS3, NCmyc and CerS3myc cells. CerS mRNA levels were normalized to the housekeeping gene RPL13A. Statistical significance was determined by one-way ANOVA and Dunnett’s post-hoc multiple comparison test for A–C (*p < 0.05, **p < 0.01, ***p < 0.001, ****p < 0.0001). All group sizes n = 3, measured in triplicate.

Nearly all dihydroceramide (dhCer) (18:0;O2), ceramide (Cer) (18:1;O2) (except Cer 18:1;O2/16:0) and glycosphingolipids (Hex-Cer and Hex2Cer) were depleted in Jurkat shCerS3 cells compared to NC cells, whereas the overexpression of CerS3 leads to an accumulation of most sphingolipids in Jurkat cells (Fig. 2D,E; Table S1,2). These data demonstrate the central role of CerS3 in the sphingolipid pathway in CD4^+^ T cells.

### Downregulation of *CerS3* in T cells affects lipid ordered phases at the plasma membrane and inhibits TCR signaling

Given that CerS3 appears to affect the sphingolipid rheostat in Jurkat T cells, and the important role of sphingolipids in glycosphingolipid-enriched micro-domains, we incubated shCerS3 and shNC Jurkat T cells with the MemGlow NR12A Membrane Polarity Probe that binds solely at the plasma membrane and shifts its emission wavelength in response to lipid packing. Lipid disorder (Ld) phases are detected at > 585 nm whereas lipid order (Lo) phases containing glycosphingolipid-enriched micro-domains are detected at < 585nm. Activated shNC Jurkat T cells showed a significantly higher Lo/Ld ratio than control cells (Fig. 3A), indicating that the plasma membranes of activated Jurkat T cells contain more Lo phases than unstimulated cells. However, the shCerS3 Jurkat T cells showed no significant increase in Lo following activation and the Lo/Ld ratio was significantly lower than that in activated shNC Jurkat T cells (Fig. 3A).

**Figure 3.**
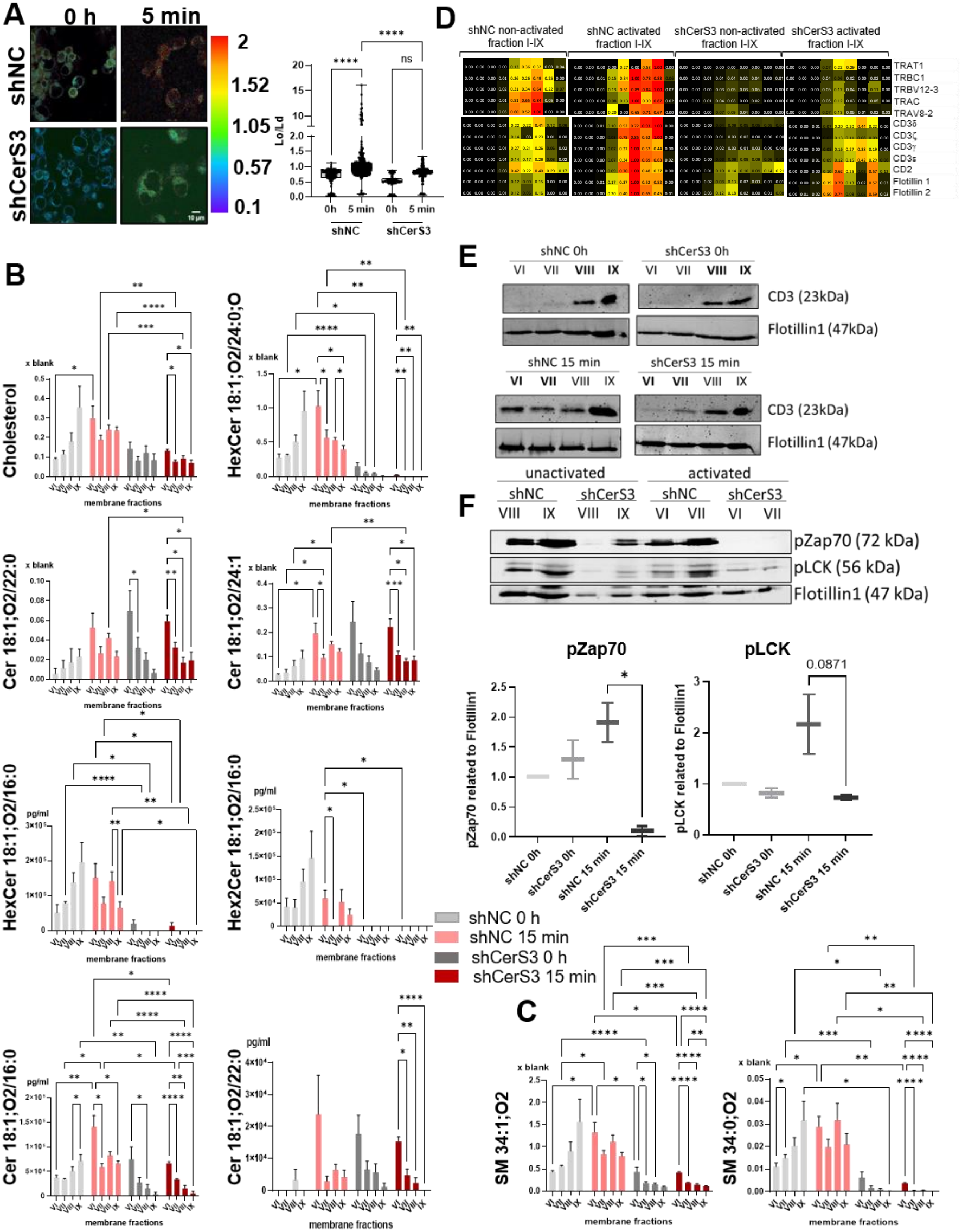
**Lipid ordered domain and TCR expression in glycosphingolipid-enriched micro-domains of shCerS3 and control Jurkat T cells**. A) Lipid order domains at the plasma membrane of shNC and shCerS3 Jurkat T cells (representative images), n = 3. The ratio between > 585 nm (lipid disorder, Ld) and < 585 nm (lipid order, Lo) were calculated from 45 (shNC 0 h), 46 (shCerS3 0 h), 60 (shCerS3 5 min) and 104 (shNC 5 min) images and displayed as a boxplot. Scale bar = 10 µm. B) Sucrose gradient membrane fractions (VI–IX) of non-activated and activated (15 min) shCerS3 and shNC cells were used for the detection Cholesterol, glycosphingolipid (Hex-Cer), Cer and SM (C) contents of membrane fractions VI–IX from non-activated and activated shNC and shCerS3 Jurkat T cells determined by LC-HRMS and LC-MS/MS, n = 3 measured in triplicate. D) TCR subdomain (TRAT1; T cell receptor-associated transmembrane adapter 1, TRBC1; T cell receptor beta constant 1, TRBV12-3; T cell receptor beta variable 12-3, TRAC; T cell receptor alpha constant, TRAV8-2; T cell receptor alpha variable 8-2) and CD3 protein expression in sucrose gradient membrane fractions (I–IX) of non-activated and activated (15 min) shCerS3 and shNC cells, detected by LC-MS/MS. E) CD3ε and flotilin1 expression in sucrose gradient membrane fractions VI–IX of non-activated and activated shNC and shCerS3 Jurkat T cells determined by Western blot, n = 2. F) Phosphorylation status of Zap70 and LCK in lipid raft fractions of non-activated (VIII and IX) and activated (VI and VII) shCerS3 and shNC Jurkat T cells, n = 2. Protein levels were normalized to flotillin-1. Data are means ± SEM. Statistical significance was determined by one-way or two-way ANOVA and Tukey’s post hoc test or an unpaired t-test (*p < 0.05, **p < 0.01, ***p < 0.001, ****p < 0.0001).

Next, we concentrated the detergent-insoluble glycosphingolipid, sphingomyelin (SM) and cholesterol-enriched fractions (lipid rafts)(Bieberich, 2018; Simons & Ikonen, 1997) of unstimulated and stimulated (15 min) shCerS3 and shNC Jurkat T cells by sucrose gradient ultracentrifugation. We identified sucrose fractions containing glycosphingolipid-enriched micro-domains by using LC-HRMS and LC-MS/MS to measure the cholesterol and glycosphingolipid content in these fractions and by western blot for the detection of flotillin-1 as a typical lipid raft marker (Fig. 3). Unstimulated shNC T cells featured cholesterol, HexCer, Hex2Cer, Cer and SM enriched in fractions VIII and IX (Fig. 3B,C; Fig. S 3A). Following stimulation, the cholesterol and sphingolipids accumulated also in fractions VI and VII. Unstimulated and stimulated shCerS3 Jurkat T cell fractions VI–IX contained significantly lower levels of HexCer, Hex2Cer, SM and cholesterol and there was no overt shift to factions VI and VII following stimulation (Fig. 3B,C; Fig. S 3A). We analyzed the proteome in these sucrose fractions using LC-MS/MS and subjected the data to a correlation profiling of glycosphingolipid-enriched micro-domains associated protein complexes. Members of the TCR as well as CD3, CD2 and CD69 proteins are mainly located in fractions V-IX in unstimulated Jurkat cells. After stimulation of Jurkat T cells a strong accumulation of these proteins in fractions VI-VIII could be detected in shNC Jurkat T cells but clearly less in stimulated shCerS3 Jurkat T cells (Fig. 3D, Fig. S 3B,C). The conformation of the CD3ε receptor cytoplasmic domain is regulated by the interaction of the CD3ε receptors Basic residue Rich Sequence (BRS), the Nck-interacting Proline-Rich Sequence (PRS) and the ITAMS with membrane lipids, thereby regulating CD3ε activity (Guo *et al*, 2017; Shi *et al*, 2013). We used western blots to detect CD3ε in glycosphingolipid-enriched micro-domains fractions. In unstimulated shNC and shCerS3 Jurkat T cells, CD3ε was mainly found in fractions VIII and IX, whereas stimulation caused a clear shift to fractions VI and VII in shNC Jurkat T cells but hardly any shift in shCerS3 Jurkat T cells (Fig. 3E). We confirmed these results by immunohistochemical staining of CD3ε in stimulated and unstimulated Jurkat T cells co-stained with the MemGlow NR12A Membrane Polarity Probe (Fig. S 3D). CD3ε was localized in the membranes of unstimulated shNC and shCerS3 Jurkat T cells and co-localized with the MemGlow NR12A detected at 600 nm, predominately indicating fluid disordered membrane domains. The signal for the probe detected at 550 nm (fluid ordered domains) was scattered throughout the cells in unstimulated shNC Jurkat T cells. Following the stimulation of shNC Jurkat T cells, CD3ε agglomerated in specific membrane regions that co-localized with the probe detected at 550 nm. This was not the case in shCerS3 Jurkat T cells (Fig. S 3D). TCR activation is directly followed by the phosphorylation of the effector proteins Zap70 and LCK, which shift to fractions VI and VII following the stimulation of shNC but not shCerS3 Jurkat T cells (Fig. 3F, Fig. S 3C). To determine whether differences in CD3ε, pZap70 and pLCK translocation in *CerS3*-knockdown Jurkat T cells also affect downstream signaling pathways, we used western blots to detect pZap70 and the translocation of transcription factors into the nucleus in Jurkat T cells silencing or overexpressing *CerS3* (Fig. S 4). AP1, NFκB (p65) and NFAT1 are typically activated by TCR signaling, and stimulated shNC Jurkat T cells showed an increase in pZap70 levels (Fig. S 4A) and the translocation of NFAT1 into the nucleus (Fig. S 4B). The same was not observed in shCerS3 Jurkat T cells. We observed no significant differences between shNC and shCers3 Jurkat cells with regard to the translocation of p65 into the nucleus or the phosphorylation of c-Jun and c-Fos (Fig. S 4C). In *CerS3*-overexpressing Jurkat T cells, Zap70 phosphorylation was enhanced but there was no translocation of NFAT to the nucleus after activation (Fig. S 4A,B). These data indicate that TCR signaling is impaired when *CerS3* is downregulated in Jurkat T cells.

### Depletion of CerS3 in T cells alleviates DSS-induced colitis in mice

To investigate whether CerS3 expression in T cells has an influence on the development of colitis, we generated T cell specific CerS3 knockout mice (CerS3-LCKCre mice) and compared them with CerS3flox mice in the DSS-induced acute colitis model. The disease score and weight loss indicate that colitis was more severe in CerS3 flox mice than in CerS3-LCKCre mice after DSS treatment (Fig. 4A,B). Compared to CerS3-LCK Cre mice, the DSS-treated CerS3flox mice suffer from significantly more severe inflammation, which was sustained by their much shorter colons and extensive disruption to the crypts, including swelling of the submucosal area (Fig. 4C,D). Inflammation was confirmed by flow cytometry focusing on circulating immune cells and colon intraepithelial lymphocytes (IELs) from CerS3flox and CerS3-LCKCre mice (Fig. 4E-H). We detected significantly more CD3^+^ cells (CD4^+^, T_reg_, CD8^+^) in the blood of CerS3flox control mice than in CerS3-LCKCre mice (Fig. 4E). In contrast, the lymph nodes of CerS3-LCKCre mice contained significantly more CD4^+^, T_reg_ and CD8^+^ cells (Fig. 4F). Also, in the thymus and the spleen of untreated CerS3-LCKCre mice lower amounts of CD3^+^ cells could be detected which were either CD4^+^, CD8^+^ or Treg cells (Fig.S5). After DSS treatment neutrophils accumulated in the blood, and neutrophils, macrophages, and CD4^+^ cells increased in the IEL fraction in both groups in comparison to controls (Fig. 4G,H). T_reg_ cells were slightly increased in the IEL fraction of CerS3-LCKCre mice after DSS treatment. Our mouse data show that depletion of CerS3 in T cells affects T cell composition in different tissues and protects against DSS-induced colitis.

**Figure 4.**
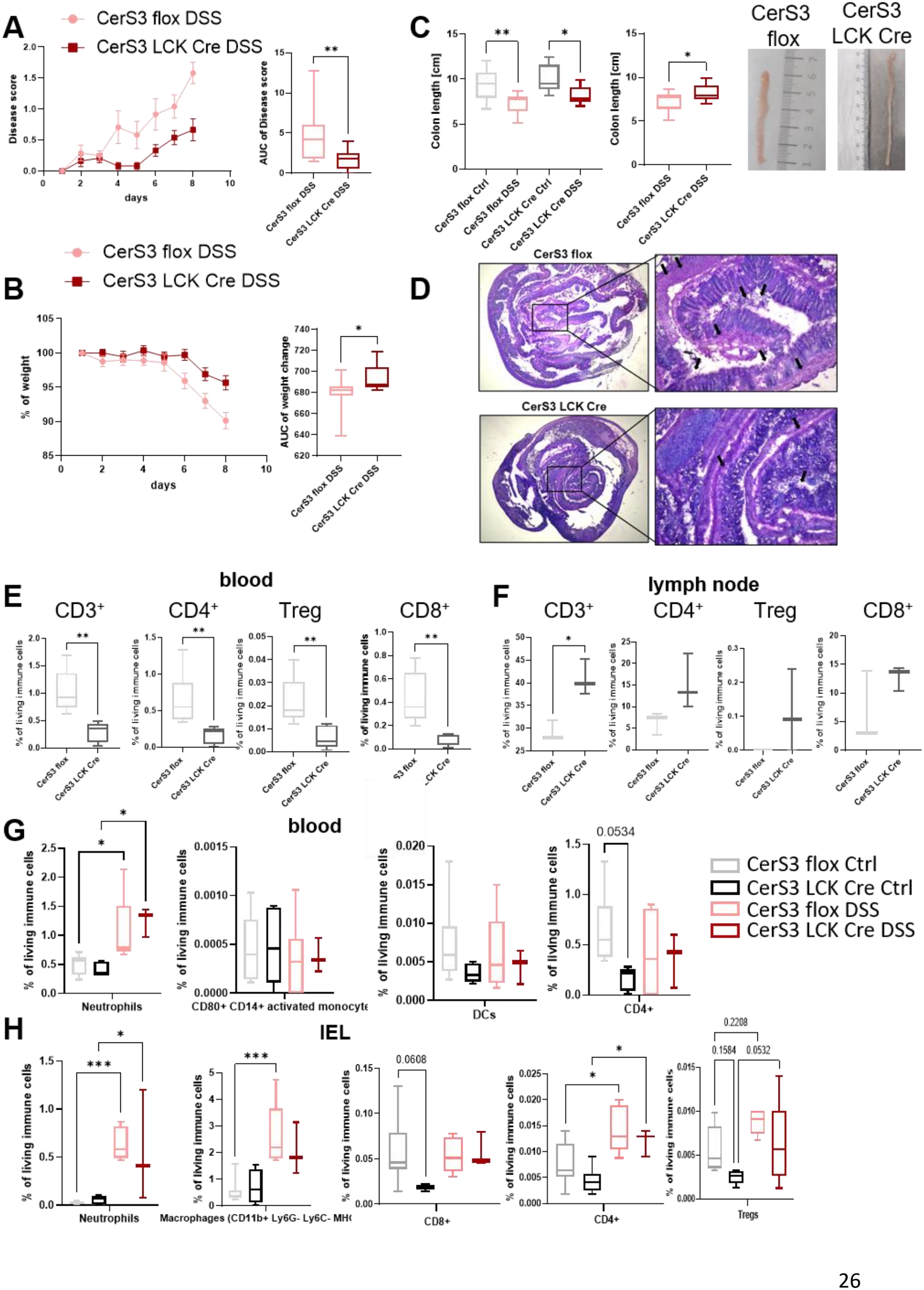
**CerS3flox and CerS3 LCKCre mice in the dextran sodium sulfate (DSS)-induced acute colitis model**. A) Disease score of mice during DSS treatment, n = 12. B) Body weight change following the consumption of 2% DSS in drinking water for 5 days, n = 12. C) Length of the colon in control and DSS-treated CerS3flox and CerS3 LCKCre mice, n = 10–12. D) Representative colon Swiss rolls from DSS-treated CerS3flox and CerS3 LCKCre mice. Tissue slices were stained with hematoxylin and the inflamed region was viewed at 10x magnification, showing disrupted crypts (black arrows). Immune cells were isolated from different organs of untreated or DSS-treated CerS3flox and CerS3 LCKCre mice and analyzed by flow cytometry. E) CD3+, CD4+, Treg and CD8+ cells in the blood of untreated CerS3flox and CerS3 LCKCre mice. CerS3flox Ctrl n = 8, CerS3flox DSS n = 7, CerS3 LCKCre Ctrl n = 5, CerS3LCK Cre DSS n = 3. F) CD3+, CD4+, Treg and CD8+ cells in the lymph nodes of untreated CerS3flox and CerS3 LCKCre mice. CerS3flox Ctrl n = 9, CerS3floxDSS n = 5, CerS3 LCKCre Ctrl n = 5, CerS3 LCKCre DSS n = 3. G) Neutrophils, activated monocytes, dendritic cells and CD4+ T cells in the blood of untreated and DSS-treated CerS3flox and CerS3 LCKCre mice. H) Neutrophils, macrophages, CD8+ T cells, CD4+ T cells and Tregs in the colonic IEL fraction of untreated and DSS-treated CerS3flox and CerS3 LckCre mice. Data are shown as min to max box blots. Statistical significance was determined by one-way ANOVA followed by Tukey’s post-hoc test or by an unpaired t-test (*p < 0.05, **p < 0.01, ***p < 0.001).

### Differentiation and cytokine release are impaired in *CerS3*^-/-^ T cells

Our *in vivo* data from mice indicate that knockdown of CerS3 in T cells affects the amount of CD3^+^ T cells and their subpopulation in different tissues as well as colitis severity. This could be either related to differences in the differentiation process of these cells or related to defects in the migration of T cells to the inflamed tissue. To investigate the first possibility, we isolated primary murine thymocytes from CerS3 LCKCre and CerS3flox mice and exposed them to cytokines as well as CD3/28 activation beads and IL-2 to induce differentiation into Th1 (10 ng/ml murine IFN-γ and 6 ng/ml murine IL-12), T_reg_ (60 ng/ml human IL-15) and cytotoxic CD8^+^ (60 ng/ml human TGF-β) cells. *CerS3*^-/-^ thymocytes differentiated into Th1 and T_reg_ cells significantly less frequently than thymocytes from CerS3flox mice (Fig. 5A). However, differentiation into cytotoxic CD8^+^ T cells was not affected in *CerS3* knockout cells (Fig. 5A). Also, the number of progenitor cells (CD3^-^CD4^+^CD8^+^) did not differ between CerS3 LCKCre and CerS3flox mice (Fig. 5A). The CerS3 LCKCre thymocytes not only showed restricted differentiation compared to CerS3flox cells, but also significantly less prolific cytokine release after activation (Fig. 5B). In human primary T cells treated with *CerS3* siRNA, IFN-γ, IL-17, TNF-α and IL-6, cytokine release was also significantly reduced 48 h after stimulation with CD2/3/28 activation beads and IL-2 (Fig. 5C). These data indicate that *CerS3* depletion in T cells impairs their differentiation into Th1 or T_reg_ cells and cytokine release after stimulation.

**Figure 5.**
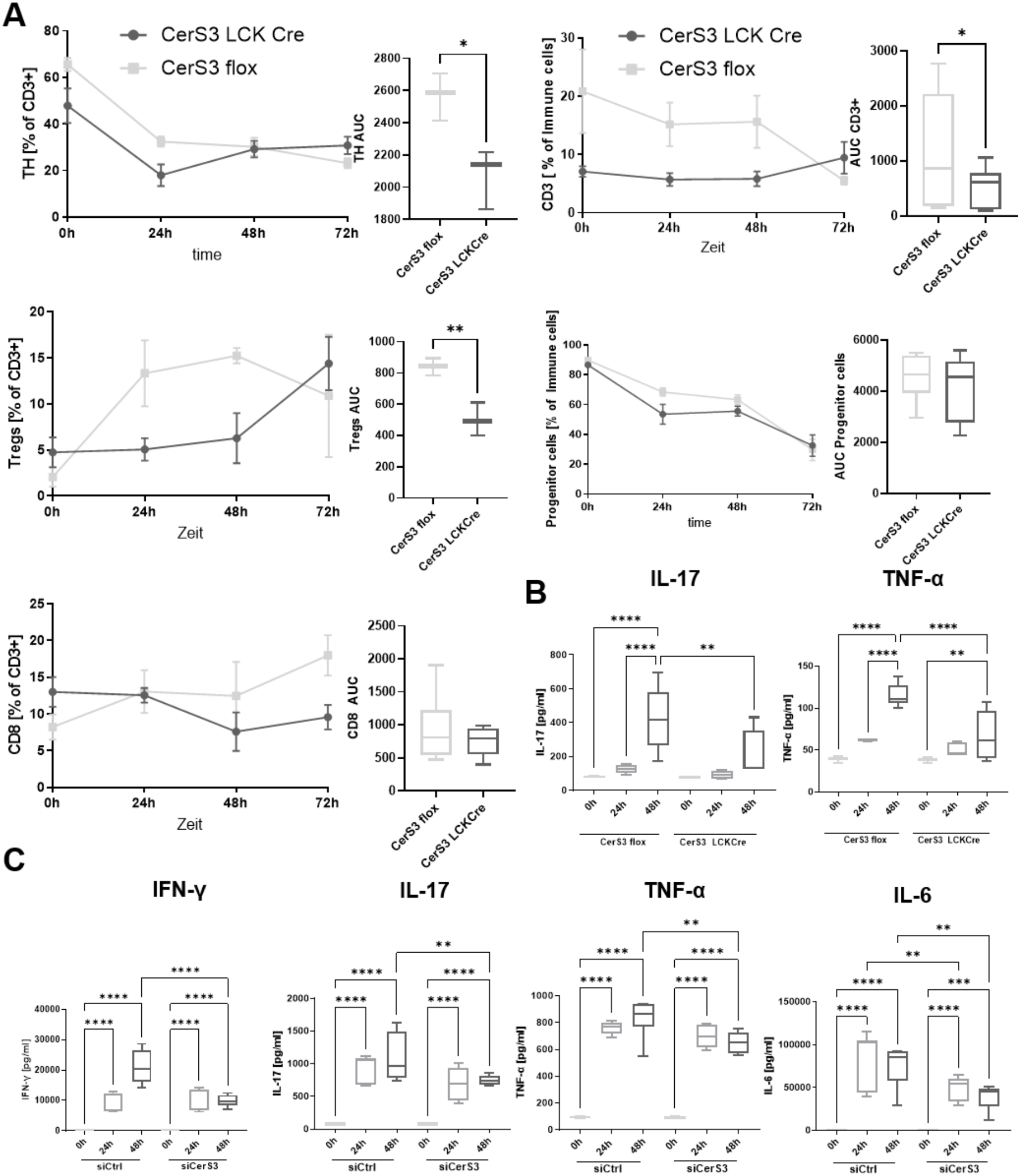
Differentiation and cytokine profile of primary CD4+ T cells. Thymocytes of CerS3 LCKCre or CerS3flox mice were differentiated into Th1, CD8+ or Treg cells for 72 h. A) The relative number of CD3+, Th, Treg, CD8+ and progenitor cells was determined after 24, 48 and 72 h by flow cytometry, n = 3–18. B) Murine thymocytes were differentiated into Th1 cells and activated for 24 or 48 h using CD2/3/28 activation beads and IL-2. TNF-α and IL-17 release were determined using the FlexSet CBA Kit, n = 3 measured in duplicate. C) Human primary CD4+T cells were isolated from the blood of healthy donors and then treated with scrambled (siCtrl) or CerS3 siRNA (siCerS3) for 48 h prior to activation with CD2/3/28 activation beads and IL-2 for 24 or 48 h. Cytokines were quantified in the supernatant using FlexSet CBA Kits, n = 3 measured in triplicate. Data are means ± SEM. Statistical significance was determined by one-way ANOVA and Tukey’s post hoc test or an unpaired t-test (*p < 0.05, **p < 0.01, ***p < 0.001, ****p < 0.0001).

### Downregulation of *CerS3* in T cells affects T cell migration

Furthermore, we tested the hypothesis whether T cells migration behavior is affected by CerS3 downregulation. In CerS3-LCKCre mice T cells were more abundant in the lymph nodes and less abundant in blood in comparison to CerS3flox mice (Fig. 4E,F). T cell migration along chemokine or S1P gradients is necessary for T cell recruitment to tissues or secondary lymphoid organs. Typical chemokine receptors involved in the recruitment of T cells include the α_4_β_7_ integrin heterodimer, CXCR4 and CCR5, as well as S1P1 and S1P4. S1P1 is one of the most important receptors for lymphocytes migrating from lymphoid organs and is targeted by several immunomodulatory drugs, such as FTY720 and ozanimod (Matloubian *et al*, 2004). We investigated the expression of these receptors at mRNA and protein levels. *S1P1* mRNA levels were low in untreated shCerS3 Jurkat T cells but increased significantly in cells overexpressing *CerS3* in comparison to control cells (Fig. 6A). In contrast, *S1P4* expression was significantly upregulated in shCerS3 cells, whereas *CerS3* overexpression had no effect. These data were confirmed at protein level by western blot analysis (Fig. 6B) and by the immunohistochemical staining of S1P1 in Jurkat shNC and shCerS3 cells (Fig. 6C). Immunohistochemical staining revealed the clear membrane localization of S1P1 in shNC Jurkat T cells and weaker, whole-cell distribution in shCerS3 Jurkat T cells. S1P-induced [Ca^2+^]i increases were reduced by the downregulation of CerS3 in Jurkat T cells (Fig. 6D), showing a reduced responsiveness to S1P probably as a consequence of the reduced S1P1 expression. We performed transwell migration assays to determine whether the reduced expression of *S1P1* in CerS3-depleted T cells also affected cell migration. We found that shCerS3 Jurkat T cells as well as primary human CD4^+^ T cells transfected with *CerS3* siRNA migrated less than shNC cells along a gradient of S1P, whereas overexpression of *CerS3* accelerated the migration rate of Jurkat T cells compared to control cells (Fig. 6E).

**Figure 6.**
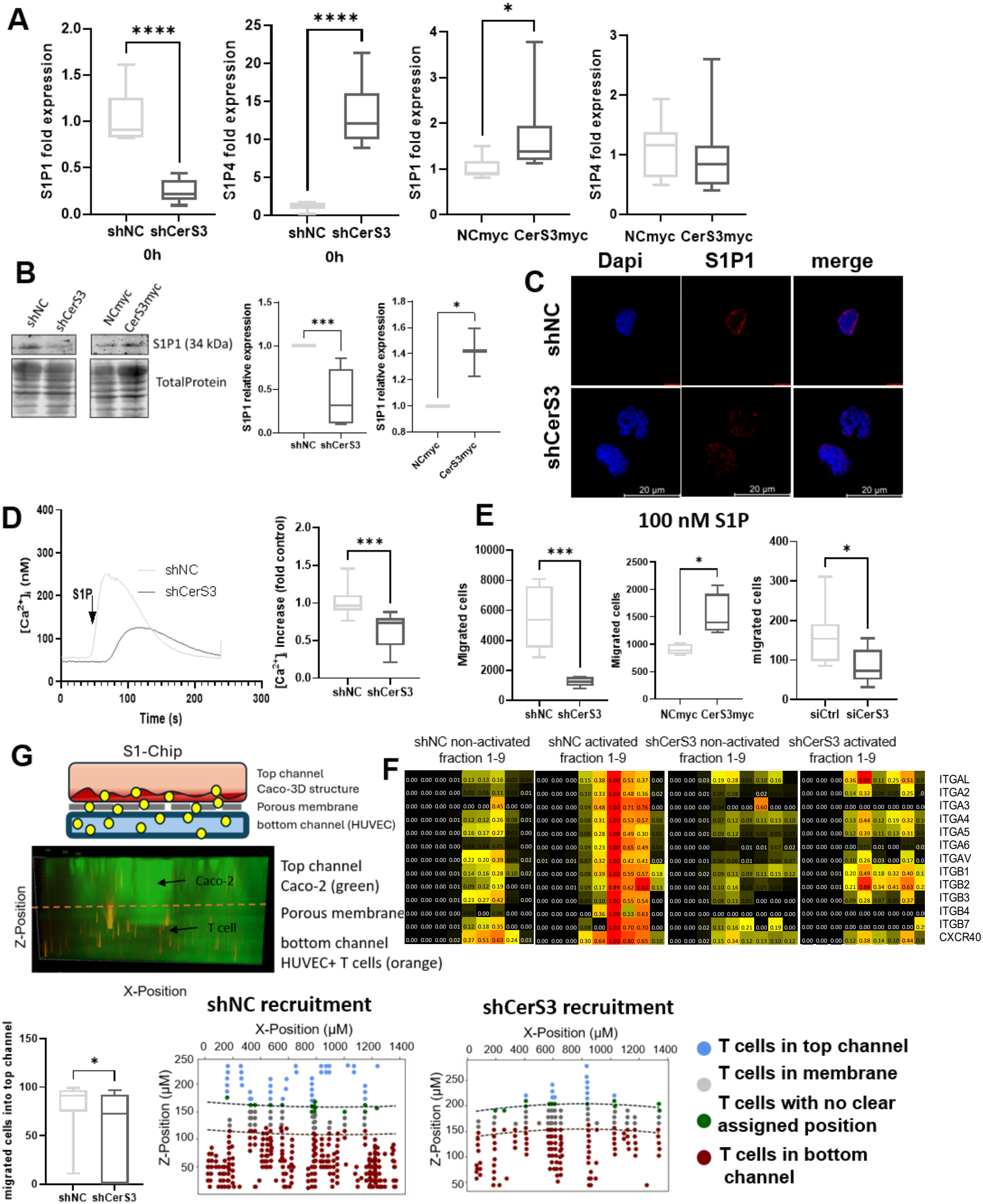
S1P and inflammation-dependent migration of *CerS3*-downregulated CD4^+^ T cells. A) S1P1 and S1P4 mRNA levels in shCerS3 and control (shNC) and CerS3myc and control (NCmyc) Jurkat T cells normalized to RPL13A expression, n = 3 measured in triplicate. B) S1P1 protein levels in shCerS3 and control and CerS3myc and control Jurkat T cells, n = 3. C) Representative immunofluorescence images of S1P1 in non-activated shCerS3 and shNC Jurkat T cells, n = 3. D) Intracellular calcium concentrations following S1P treatment in shCerS3 and shNC Jurkat T cells, n = 3 measured in triplicate. E) S1P-dependent (100 nM) migration of shCerS3 and shNC and CerS3myc and NCmyc Jurkat T cells and siCerS3-treated and control (siCtrl) human primary CD4^+^ T cells, n = 3 in triplicate. F) Integrins (ITG) and chemokine receptor (CXCR4; C-X-C chemokine receptor type 4) relative expression level in sucrose gradient membrane fractions (I–IX) of non-activated and activated (15 min) shCerS3 and shNC cells, detected by LC-MS/MS. G) Basolateral T cell recruitment to inflammatory colon-on-chip. Original fluorescence picture and a schematic diagram of a S1-Chip. An inflammatory chemokine cocktail (IP10, MIP-3α, MEC, GPR15L, TECK, MCP-1, SDF-α and MIP-3β, each 100 ng/ml) was added to the (upper) colon channel. TNFα was added as a priming stimulus to the (lower) endothelial cell channel to support T cell adhesion. The lower channel was then perfused with either shNC or shCerS3 Jurkat T cells for 4 h. After 72 h recruitment, z-stacks representing different positions within the chips were analyzed, n = 5. T cell positions were determined using the 3D object counter plugin for ImageJ2/Fiji and a script provided by Emulate. Dot plots and positions within the chip were analyzed using the ICR_sClustering.py python script also provided by Emulate. Representative dot plots of T cell positions within the z-stacks of the chips are shown. Data are means ± SEM. Statistical significance was determined with an unpaired t-test (*p < 0.05, **p < 0.01, ****p < 0.0001).

Our proteome analysis revealed that several integrins, as well as CXCR4 are less expressed in sucrose fractions of activated shCerS3 Jurkat cells in comparison to activated shNC Jurkat cells (Fig. 6F). Therefore, we used the colon organ-on-chip model comprising two channels separated by a porous membrane, to test of these changes also affect the migration of T cells in the context of colon inflammation. The upper channel was seeded with Caco-2 cells that generate a 3D colon epithelium, which was perfused with medium containing a chemokine cocktail to simulate IBD-like colon tissue. The lower channel was seeded with HUVECs that formed a vessel-like structure, which was perfused with Jurkat shNC or shCerS3 T cells previously stained with PKH26. After 72 h, we analyzed the extent of migrated Jurkat cells in the different areas of the chip (Fig. 6G). We found that shCerS3 cells migrated less into the inflamed colon epithelium than shNC cells. These organ-on-chip data indicate that in CerS3 downregulated CD4^+^ T cells migration into inflamed colon tissue is impaired.

## Discussion

Expression of several *CerS* genes is compensatively modulated when the expression of one specific CerS is disrupted (El-Hindi *et al*, 2022; Mullen *et al*, 2011; Raichur *et al*, 2014). However, in CerS3-depleted Jurkat cells, the upregulation of *CerS1* did not compensate for the downregulation of *CerS3* as shown by the sphingolipid status of shCerS3 Jurkat T cells. This indicates that CerS3 has a unique function in T cells which cannot be replicated by other CerS. CerS3 has a broad substrate range, using acyl chains from C_18:0_ to C_26:0_ to form Cer (Mizutani *et al*., 2006). The dynamic physical properties of membranes depend on the lipid composition and order, which contributes to receptor signaling (Arish *et al*, 2015; Grosch *et al*, 2012; Sunshine & Iruela-Arispe, 2017; Thelen & Legler, 2018). We confirmed that shCerS3 Jurkat T cells contain fewer Lo phases in the plasma membrane following activation, affecting the function of the TCR in glycosphingolipid-enriched lipid rafts (Dinic *et al*., 2015; He *et al*, 2005; Janes *et al*, 2000; Kabouridis, 2006; Schieffer *et al*, 2014). TCR activity and accumulation in glycosphingolipid-enriched micro-domains, where TCR nanoclusters are more sensitive to activation, are regulated by cholesterol and sphingolipids (Pathan-Chhatbar *et al*, 2020). The lipid changes in shCerS3 Jurkat cells therefore appear to be responsible for the improper integration of the TCR into these glycosphingolipid-enriched micro-domains, which impair its activity by preventing the formation of nanoclusters. TCR co-stimulation by CD28 also depends on the redistribution and clustering of CD28 in glycosphingolipid-enriched micro-domains (Viola *et al*, 1999). T cell stimulation with anti-CD28 beads causes ganglioside GM1 to accumulate in these domains in a contact zone around the bead (Molon *et al*, 2022; Viola *et al*., 1999). This was observed in shNC but not shCerS3 Jurkat T cells, meaning in the latter case that the most important structural features of glycosphingolipid-enriched micro-domains, enabling the assembly of proteins into signaling complexes, are disrupted. This has a direct impact on TCR activation and subsequent signaling events, which at least also limits NFAT1 translocation in *CerS3*-downregulated T cells. Th2 lineage differentiation depends on NFAT1 interacting with GATA3 in response to the induced secretion of IL-4 (Stark *et al*, 2019; Yagi *et al*, 2011), whereas Th1 lineage differentiation is promoted by NFAT1 interacting with STAT4 in response to IFN-γ (Hermann-Kleiter & Baier, 2010; Smeltz *et al*, 2002). Cell differentiation and the release of pro-inflammatory cytokines (TNF-α, IFN-γ, IL-17 and IL-6) were inhibited in siCerS3-treated primary human CD4^+^ T cells and murine CerS3 LCKCre thymocytes. Both mechanisms are relevant for the pro-inflammatory activity of T cells and contribute to the development of colitis in the colon (Xavier & Podolsky, 2007). This is underlined by the use of TNF-α inhibitors (e.g., infliximab, adalimumab and certolizumab) for the treatment of IBD. The limited cytokine release by CD4^+^ T cells from CerS3-LCKCre mice therefore seems jointly responsible for the reduced inflammation in the DSS-induced colitis model. In human colon tissue from colitis patients recently activated CD4^+^ and CD4^+^/CD25^+^/FOXP3^+^ T cells are CerS3-positive, which further supports the importance for CerS3 in the activation and differentiation of CD4^+^ T cells. According to our in vitro data CerS3 expression decreased in activated CD8+ T cells in colon tissue of human colitis patients. Activated CD8^+^/CD69^+^ T cells contribute to inflammation in colon tissue of colitis patients (van Eijs *et al*, 2023). Interestingly, CerS3 is highly expressed in recently activated double-positive CD4^+^/CD8^+^/CD69^+^/CD62L^+^ T cells in colon tissue from colitis patients, whereas it is hardly detectable in CD4^+^/CD8^+^/CD69^+^ cells. Double-positive CD4^+^/CD8^+^ T cells exhibit a memory phenotype and secrete high levels of cytokines upon stimulation (Pahar *et al*, 2006). Double-positive T cells that develop from CD4^+^ Th2 cells can suppress inflammation by secreting IL-10 (Das *et al*., 2003). Double-positive T cells that develop from CD8^+^ single T cell secret perforin and granzyme as well as IL-17, IFN-γ and TNFα, indicative for inflammatory T cells (Hess *et al*, 2023). The expression of CerS3 in CD4^+^/CD8^+^ double-positive T cells may indicate the single-positive cell lines from which they developed. However, double positive tissue resident T cells can also differentiate back to single positive cells (Li *et al*, 2026), whether CerS3 can influence this switch is unknow. In conclusion, the phenotype/activity status of T cells may be influenced by CerS3 expression. Further experiments are required to determine which T cell sublineages are affected by CerS3 expression and how CerS3 influences their activity.

In this context it remains to be determined how the regulation of CerS3 is controlled in T cells. The CerS3 promoter is unusually complex, spanning approximately 42 kilobases (http://genome.ucsc.edu) Multiple predicted transcription factor binding sites are present, including GATA, IKZF1, and ELF1—all factors known to influence T-cell differentiation. Moreover, predicted interactions between these binding sites and distal enhancers suggest that a reductionist or fragment-based promoter analysis would yield inconclusive results.

In addition to transcriptional regulation, a predicted miR-150-5p binding site has been identified in the 3′-UTR of CerS3 (McGeary *et al*, 2019), raising the possibility that post-transcriptional mechanisms also modulate CerS3 expression. Given this multilayered regulatory landscape, a comprehensive analysis of CerS3 regulation lies beyond the scope of the present study. Nevertheless, our data indicate that CerS3 expression is differentially regulated in CD4⁺ and CD8⁺ T cells following activation.

Another major anti-inflammatory mechanism *in vivo* is the limited migratory activity of *CerS3*-downregulated T cells, as we confirmed *in vitro* and *in vivo*. In the latter context, we observed fewer CD4^+^ T cells in the blood but more in the lymph nodes of untreated CerS3-LCK Cre mice compared to CerS3flox controls. T cell migration is highly dependent on the S1P1 receptor binding to S1P (Matloubian *et al*., 2004; Thangada *et al*., 2010). The S1P/S1P1 axis is relevant in the context of T cell migration from lymph nodes to blood vessels and also into the gut, and is important for the development of colitis (Galvan-Pena *et al*, 2024). Novel S1P receptor modulators such as ozanimod are therefore used as additional treatment options for colitis. Interestingly, the migration of T cells from tissue into afferent lymphatic vessels is dependent on S1P1 and S1P4, the latter responsible for migration via VCAM-1(Xiong *et al*, 2019). Given the upregulation of *S1P4* in shCerS3-knockdown Jurkat T cells, it is possible that the emigration of T cells from tissues is not hindered, but this needs to be addressed in further experiments.

Our study highlights the role of CerS3 in the inflammatory pathology of colitis. *CerS3* knockdown in T cells inhibits migration of T cells which is also targeted by colitis drugs such as vedolizumab and ozanimod. These drugs achieve clinical remission for moderate to severe colitis patients, but they lose efficacy in second-line or third-line therapy and often cause side effects because their targets are not only relevant in colitis. Therefore, there is a medical need for new drug targets addressing chronic inflammation. CerS3 inhibits also the activation and therefore the cytokine release of CD4^+^ cells, which is an additional anti-inflammatory effect. Furthermore, CerS3 is a good candidate because its expression in humans is limited to a few tissues (mainly testes and skin) and it is upregulated in CD4^+^ T cells after activation. Patients with loss-of-function *CerS3* mutations suffer from autosomal recessive congenital ichthyosis, and complete *CerS3* knockdown in mice is lethal due to the disruption of the skin barrier function(Diociaiuti *et al*, 2024; Eckl *et al*, 2013; Hotz *et al*, 2023; Jennemann *et al*., 2012). In testes, CerS3 is required for the completion of meiotic cytokinesis (Rabionet *et al*, 2015). T cell-specific *CerS3* targeting is therefore likely to avoid side effects involving these wider functions. Given that *CerS3* knockdown in T cells delayed the development and reduced the severity of colitis *in vivo,* this enzyme is also likely to be relevant in other CD4^+^ T cell-driven inflammatory diseases. However, before CerS3 can be considered a viable treatment option for chronic inflammation in humans, the specific T cell subsets affected by CerS3 must be more precisely determined.

## Materials and Methods

### Animal model and study design

Animal experiments were approved by the local Ethics Committee for Animal Research (Regierungspräsidium Darmstadt, Germany; FK2008). CerS3fl/fl (CerS3flox) mice, in which exon 7 of CerS3 is flanked by LoxP sites, were obtained from Dr. Roger Sandhoff (DKFZ, Heidelberg, Germany). LCKCre (B6-Cg-Tg(Lck-cre)548Jxm) mice were obtained from the Jackson Laboratory (via Charles River, Sulzfeld, Germany). The two strains were crossed to generate CerS3fl/fl LCK-Cre+ (CerS3 LCKCre) mice, resulting in a T cell–specific knockout of CerS3.

To induce acute colitis, n ≤ 12 male and female mice (9 weeks of age) received 2% (w/v) dextran sulfate sodium (DSS) in drinking water for 5 days, followed by normal water for 2–3 days. Control mice received normal water throughout. Animals were monitored daily and scored for body weight, physical condition, and stool characteristics (El-Hindi *et al*., 2022).

Because treatment allocation had to be documented within the animal facility, the study could not be performed in a fully blinded manner. Randomization procedures were implemented to minimize allocation bias, and outcome assessments were conducted in a blinded fashion whenever feasible.

On day 8, mice were euthanized, and blood and tissue specimens were collected for analysis as described in subsequent sections. Required group sizes were calculated using GPower 3.1.0. Statistical analyses were performed using GraphPad Prism 11.

### Multiplex immunohistochemistry and immunofluorescence analysis

For the investigation of immune cells in human colon tissues, the human colon multi-disease type tissue array CO245B (BioCat, Heidelberg, Germany) was used. The tissue array contains six control colon tissues and six ulcerative colitis cores. Opal Multiplex IHC Kit (Quanterix, Billerica, Massachusetts,, USA) in the BOND-RX Multiplex IHC Stainer (Leica, Wetzlar). The following primary antibodies were used in two different panel: CD4 (ab133616; abcam), CD3 (ab16669; abcam), CerS3 (HPA006092; Merck), CD8 (ab4055; abcam), CD25 (14-0256-82; Thermo fisher), FoxP3 (ab20034; abcam) and CD20 (ab9475; abcam), CD11b (48893S; CST), CD163 (ab182422; abcam), CD206 (91992S; CST), CD68 (M087601-2; DAKO), CD44 (HPA005785; Merck), CD69 (ab233396, abcam), CD62L (ab324590; abcam), and as secondary antibody Polyclonal Goat Anti-Mouse; HRP (P0447; DAKO) and Polyclonal Goat Anti-Rabbit; HRP (P0448; DAKO) in sequential staining. Nuclei were counterstained with 4′,6-diamidino-2-phenylindole (DAPI, FP1490, Quanterix) and mounted with Fluoromount-G (SouthernBiotech, Birmingham, AL). To test epitope stability of all targets, tissue sections were repeatedly subjected to heat-induced antigen retrieval, and changes in antigen-dependent signal after staining were monitored. The order of antibody staining was selected based on this validation process. A Polaris imaging system (Quanterix) was used to image the slides at 20x magnification.

### Cell culture

All cells were maintained at 37 °C in a 5% CO_2_ incubator. The human CD4^+^ T cell Jurkat cell line was cultured in RPMI 1640 medium containing 10% fetal bovine serum (FBS), 2 mM GlutaMax, 50 U/ml penicillin and 50 µg/ml streptomycin (1% P/S). Primary human CD4^+^ cells were maintained in TexMACS medium. The human colon cancer cell line Caco-2 was cultured in Gibco minimum essential medium (MEM) containing Earle’s salts and l-glutamine, supplemented with 10% (v/v) FBS, 1% (v/v) Gibco MEM non-essential amino acids (NEAA), and 1% P/S. Human umbilical vein endothelial cells (HUVECs) for colon chips were maintained in endothelial cell basal medium (ECBM) with 10% Gibco large vessel endothelial supplement (LVES) and 1% P/S. *Replicates*. All *in vitro* experiments were performed in at least three independent biological replicates. RT-PCR measurements were conducted in technical triplicates for each biological replicate. When relevant, kinetic and concentration-dependent behaviors were evaluated to determine the optimal measurement point.

### T cell activation

Human T cells were activated using human CD2/3/28 activation beads and 200 U/ml IL-2. Primary murine thymocytes (cultured in RPMI 1640 medium supplemented with 1% P/S, 1% NEAA, 1% essential amino acids, 1% sodium pyruvate, 1% HEPES and 10% FBS) were activated using mouse T-Activator CD3/28 dynabeads, 50 mM β-mercaptoethanol, 200 U/ml human IL-2 and 20 ng/ml human IL-7.

### CerS3 knockdown and overexpression in Jurkat T cells

*CerS3* expression was decreased by lentiviral transduction. HEK293T cells were transfected with vectors containing shCerS3 (GIPZ CerS3 V3LHS_ 373185, V2LHS_118759, V3LHS_373183) or a negative control (shNC) shRNA (GIPZ non-silencing lentiviral shRNA control) and lentiviral packaging vectors. Viral particles from transfected HEK293T cells were precipitated using the PEG-it VPS Kit and used to transduce Jurkat T cells. Stably transduced cells were selected with 1.5 µg/ml puromycin and transduction efficiency was determined by fluorescence microscopy. *CerS3* overexpression was achieved by transfection with CerS3 cDNA carrying a myc tag (vector LASS3) or the pCMV6-Entry vector expressing the myc tag alone as a control (NCmyc). Cells were transfected with 250 ng plasmid DNA using GeneJuice reagent and were selected with 200 ng/ml neomycin.

### siRNA treatment of primary T cells

*CerS3* expression was transiently suppressed in primary T cells using Accell siRNA. Primary cells were washed with Dulbecco’s phosphate buffered saline (DPBS) and resuspended in Delivery Medium, followed by treatment with Accell SMARTpool *CerS3* siRNA or Accell Green non-targeting siRNA (siCtrl) as a negative control. Treatment was carried out for 48 h with 200 U/ml IL-2. Cells were then activated as above and harvested after 24 or 48 h for RNA isolation.

### Isolation of murine immune cells and flow cytometry

Immune cells of the colon from the intraepithelial lymphocyte fraction (IEL) were isolated using the murine Lamina Propria Dissociation Kit following the manufacturer’s instructions (Oertel *et al*, 2017). WBCs were obtained by mixing EDTA blood 1:1 with HEPES following the lysis of erythrocytes with 1× erythrocyte lysis buffer (10× buffer: 89.9 g/L NH_4_Cl, 10 g/L KHCO_3_, 370 mg/L tetrasodium EDTA, pH 7.4). Cells were washed with PBS and resuspended in FACS Flow buffer. Immune cells were obtained from lymph nodes, spleen and thymus tissue by mechanical disruption of the tissue using a 5-ml syringe. The cell suspension was then pushed through a 40-µm cell strainer. Cells were lysed with erythrocyte lysis buffer and washed with PBS before resuspension in FACS Flow buffer.

Cells were blocked with FcR blocking reagent for 15 min at room temperature and then stained for 15 min at room temperature with an antibody cocktail (CD3-PE-CF594, CD4-BV711, CD11b-BV510, CD11c-AlexaFlour700, CD14-PE, CD19-APC-H7, CD25-PE-Cy7, CD80-FITC, GITR-FITC, Ly6G-APC-Cy7, MHC-II-BV605, NK1.1-PE, 7-AAD-PE-Cy5, CD8-eVolve 655, CD36-APC, Ly6C-PerCP-Cy5.5 and F4/80-PE-Cy7). Stained cells were washed once with FACS Flow buffer and then resuspended in same for flow cytometry on a FACS symphony B 5 instrument (special order, BD Biosciences, Heidelberg) running BD FACSDiva software. Immune cell populations were analyzed using FlowJo v10. The gating strategy is shown for IEL in Fig. S6A, spleen, thymus in Fig. S6B, blood in Fig. S6D and lymph nodes in Fig. S6E.

### Isolation of human primary T cells

Buffy coats were obtained from the Deutsche Blutspendedienst. CD4+ or CD8+ cells were isolated with StraightFrom Buffycoat REAlease MicroBeads following the manufacturer’s instructions. Briefly, CD4/8 Biotin Beads were added to the buffy coat along with anti-biotin microbeads. The mixture was transferred to whole blood columns that were placed on a magnetic QuadroMACS Separator and washed twice with SB Buffer. Labeled cells were then released with REAlease Bead Release Reagent. CD4 biotin beads were removed by centrifugation (300 x g for 10 min) and the cells were resuspended in SB Buffer and REAlease Reagent and incubated for 5 min at room temperature. Cells were then resuspended in TexMACS medium at a density of 1×10^6^ cells/ml.

### Cytokine analysis

Cytokines were detected using FlexSet CBA Kits according to the manufacturer’s instructions. Cell supernatants were mixed with antibody beads and incubated for 1 h at room temperature followed by 2 h with the detection reagent at room temperature. FACS Flow buffer was added to the samples and the cytokine-antibody beads were analyzed by flow cytometry.

### Differentiation assay

Following stimulation, murine thymocytes were treated with various cytokines to induce differentiation into three different subpopulations. Th1 cells were produced by treatment with 10 ng/ml murine IFN-γ. Treg cells were produced by treatment with 60 ng/ml human IL-15. Cyto-toxic T cells (CD8+) were produced by treatment with 60 ng/ml human TGF-β. Cells were stained according to the Immune Cell panel and 250,000 events were measured for each time point by flow cytometry with FlowJo software. The gating strategy is shown in Fig. S6C.

### Migration assay

We seeded 1×10^6^ Jurkat T cells in RPMI 1640 + Glutamax medium supplemented with 4% fatty acid-free bovine serum albumin (BSA) onto transwell inserts with 8-µm pores in a 24 well plate. The cells were incubated for 2 h at 37 °C before transferring the inserts to wells containing medium lacking FBS but supplemented with 100 nM S1P, or medium containing 10% FBS for 2 h at 37 °C. We seeded human primary CD4^+^ T cells in RPMI 1640 + Glutamax medium supplemented with 1% fatty acid-free BSA onto transwell inserts with 3-µm pores in a 24 well plate and incubated them for 10 min as above before transfer to medium containing 1% human albumin with or without 100 nM S1P for 4 h at 37 °C. The cells were then collected, centrifuged and resuspended in FACS Flow buffer before flow cytometry as above. The gating strategy is shown in Fig. S6E.

### Calcium measurement

Jurkat cells were washed with Hank‘s balanced salt solution (HBSS; 118 mM NaCl, 5 mM KCl, 1 mM CaCl_2_, 1 mM MgCl_2_, 5 mM glucose and 15 mM HEPES, pH 7.4) and centrifuged gently. We resuspended 1×10^7^ cells in HBSS + Ca^2+^ containing 1 µM fura-2-AM ester and incubated for 1 h at room temperature in the dark. The cells were then washed twice with HBSS + Ca^2+^ and placed in a cuvette at a density of 1×10^6^ cells/ml for fluorescence spectrophotometry using a Hitachi F2500 instrument. The excitation wavelength was altered between 340 and 380 nm and emission was recorded at 510 nm. The cells were stimulated with 1 µM S1P. [Ca^2+^]_i_ was calculated after determination of maximum and minimum fluorescence with 1.5 % digitonin and 15 mM EGTA, respectively, according to (Grynkiewicz *et al*, 1985).

### Western blot analysis

Cell pellets were lysed by sonication in PhosphoSafe Extraction Reagent with 7× cOmplete protease inhibitor and DTT, and the protein extract was recovered by centrifugation. The total protein concentration was determined using Bradford reagent. We mixed 50 µg of protein 4:1 with Laemmli buffer (50 mM Tris, 384 mM glycine, 0.1% SDS, 0.01% bromphenol blue, 20% β-mercaptoethanol) and heated each sample to 95°C before separation by SDS-PAGE on 7.5%, 10% or 12% polyacrylamide gels. The proteins were transferred to a nitrocellulose membrane using the TurboBlot system. Total protein was stained by incubation for 1 min with Ponceau S in 0.1% TCA and then washed with water before scanning. The membrane was blocked with 5% milk powder in PBS. Primary antibodies were diluted in 3% BSA in PBS before overnight incubation with the membrane at 4 °C. The following antibodies (and dilutions) were used: phospho-Zap70 (1:200), Zap70 (1:200), NFAT1 (1:200), NFκB p65 (1:200), c-Fos (1:200), phospho-c-Jun (1:200), c-Jun (1:200), β-actin (1:1000), CD3ε (1:1000), phospho-LCK (1:200), CerS3 (1:100), p84 (1:1000), Flotillin1 (1:200), S1P1 (1:200), integrin 4 (1:10,000), integrin 7 (1:500). Membranes were also incubated for 1.5 h with secondary antibodies conjugated to IRDye800 or IRDye700 (1:10000). Antibody binding was visualized with an Odyssey infrared scanner and quantified using Image Studio Lite software. For target proteins that were not normalized to p84 or β-actin housekeeping proteins, the nitrocellulose membranes were dried at 37 °C on a filter paper prior to blocking. After re-hydration with PBS, the membrane was incubated with Revert™ Total Protein Stain (LICOR biosciences, Lincoln USA). After three washes with Revert wash buffer, the membrane was scanned as above.

### RNA isolation, cDNA synthesis and qRT-PCR

Total RNA was extracted from Jurkat cells for the quantification of *CerS* gene expression using the Qiagen RNA isolation kit. The RNA Revert 700 Total Protein Stain was eluted in 20 µl DNase/RNase-free water and mRNA was reverse transcribed into cDNA using the verso cDNA synthesis kit. The amount of mRNA was determined by quantitative real-time PCR (qRT-PCR) using the SYBR Select Master Mix and ORA SEE qPCR Green ROX Master Mix on the QuantStudio 5 system. We used the comparative cycle threshold (CT) method and *CerS* gene expression levels were normalized to *RPL13A* for Jurkat T cells and human primary T cells using existing primers(El-Hindi *et al*, 2020). Murine *CerS* gene expression in T cells was normalized to *PPIA* using forward primer 5′-GCT GGA CCA AAC ACA AAC GG-3′ and reverse primer 5′-GCC ATT CCT GGA CCC AAA AC-3′.

### Histological analysis of colon Swiss rolls

Dissected mouse colons were cut longitudinally, rolled from distal to proximal, embedded in TissueTek O.C.T. solution and stored at –80 °C. The embedded samples were cut into 10-µm slices using a CM 3050S microtome and stained using the Hemacolor kit according to the manufacturer’s instructions. Sections were imaged using a BIOREVO microscope with a 10×/0.3 objective and merged with BZ II Analyzer at room temperature.

### Immunofluorescence staining of T cells

Jurkat T cells were seeded at a density of 4×10^4^ cells per well in an 8-well chamber and centrifuged at 2000 rpm for 15 min before fixing in 4% paraformaldehyde (PFA) for 15 min and permeabilizing in PBS + 0.01% Triton X-100 (PBST) for 3 min. The cells were blocked with PBST + 5% BSA and incubated overnight with anti-S1P1 (sc-48356) or anti-CD3ε (D7A6E) primary antibodies in PBST + 1% BSA at 4 °C. After washing with PBS, the cells were incubated for 1.5 h with the secondary antibody (anti-mouse Cy3, goat anti-rabbit IRDye 680 RD) in PBST + 1% BSA. The cells were also stained with 10 nM MemGlow NR12A Membrane Polarity Probe for 10 min and with DAPI for 7 min at room temperature. The cells were mounted using Aqua Poly/Mount and imaged using a Stellaris 8 confocal microscope with a 40× objective at room temperature.

### Quantification of sphingolipids

Sphingolipids in Jurkat T cells were quantified by liquid chromatography tandem mass spectrometry (LC-MS/MS). Cell pellets or 10-µl lipid raft fractions were resuspended in 200 µl extraction buffer (30 mM citric acid, 40 mM disodium hydrogen phosphate) with 20 µl internal standard solution (mixture of all internal standards in 2:1 v/v chloroform/methanol and 0.1% butylated hydroxytoluene) and 600 ml extraction buffer (15:83:2 v/v/v methanol/chloroform/hydrochloric acid). The samples were vortexed and centrifuged at 15,000 rpm before the organic phase (lower phase) containing the lipids was evaporated at 45 °C under a stream of nitrogen. The sample was resuspended in 50 µl tetrahydrofuran/0.2% formic acid and 10 mM ammonium formate (9:1, v/v) and analyzed as shown in Table S3. The injection volume was 5 µl. All reference substances and internal standards were obtained from Avanti Polar Lipids (Alabaster, USA) with the exception for Cer d18:1/24:0-d4 (Chiroblock, Wolfen, Germany). Data were analyzed using the internal standard method (isotope dilution mass spectrometry) with Analyst v1.7.1 and MultiQuant v3.0.3.

### Lipidomics analysis by LC-HRMS

Lipid profiles were analyzed as previously described (Merz *et al*, 2025). Briefly, 10-µl isolated membrane fractions were extracted using a liquid-liquid method with methyl-tert-butyl ether and methanol for analysis on an Exploris 480 Orbitrap MS coupled to a Vanquish horizon UHPLC system. The samples were fractionated on a Zorbax RRHD Eclipse Plus C8 column (50 mm x 2.1 mm ID, 1.8 µm particle size) with a pre-column of the same type using 0.1% formic acid and 10 mM ammonium formate in water as mobile phase A and 0.1% formic acid in 2:3 (v/v) acetonitrile:isopropanol as mobile phase B.

Pooled membrane fraction samples (I–IX from all samples) along with replicates of human plasma samples were distributed along the extraction rounds and chromatographic run to verify system stability. Results for relative quantification were evaluated based on a predefined target list using TraceFinder v5.1 and normalized with one internal standard per lipid class (Table S4). The target list is provided in Table S5.

### Proteomics analysis by LC-MS/MS

Sucrose gradient fractions form Jurkat shNC and shCerS3 cells activated (15 min, human CD2/3/28 activation beads and 200 U/ml IL-2) or non-activated were further analyzed by quantitative mass spectrometry. Proteins of each fraction was precipitated by Trichloroacetic acid (TCA, final concentration 20% w/v) and washed two times with 80% cold acetone. Protein pellets were solubilized in LDS sample buffer + DTT (NUPAGETM, Thermo Fisher Scientific) and boiled for 5 minutes at 95°C. Proteins were separated in a 10% acrylamide gel (Bis-Tris gels, NUPAGETM Minigels, Thermo Fisher Scientific) for a few millimeters. Each lane of a SDS gel was cut into 4 equal fractions and collected in 96 filter well plates. Gel pieces were subjected to multiple washes with 60% methanol and 50 mM ammonium bicarbonate (ABC). Excess liquid was removed by centrifugation at 600 ×g for 2 minutes. Proteins were reduced in 10 mM DTT and 50 mM ABC at 56 °C for 1 hour, followed by alkylation in 30 mM iodoacetamide and 50 mM ABC for 45 minutes. Proteolytic digestion was carried out overnight at 37 °C using sequencing-grade trypsin (Promega) in 50 mM ABC supplemented with 0.01% Protease Max (Promega) and 1 mM CaCl₂. Peptides were eluted using 30% acetonitrile (ACN) and 3% formic acid, and recovered by centrifugation. Samples were then dried using a SpeedVac and reconstituted in 15 μL of 1% ACN and 0.5% formic acid. The peptide solutions were stored at –20 °C until mass spectrometry (MS) analysis.

Liquid chromatography - mass spectrometry (LC-MS) was performed on Q Exactive Plus mass spectrometer equipped with an ultra-high-performance liquid chromatography (UHPLC) Ultimate 3000 and a Nanospray Flex Ion-Source (Thermo Fisher Scientific, Bremen, Germany). Peptides were initially loaded onto an Acclaim PepMap trap column (100 µm × 2 cm, C18, 5 µm, 100 Å from Thermo) and subsequent separation on nano-LC column (75 µm inner diameter, 35 cm length, 365 µm OD, from MSWil, Switzerland) containing 1.9 µm Reprosil C18 resin (Dr. Maisch GmbH). Chromatographic separation was achieved using a gradient elution program with solvent A (0.1% formic acid in water) and solvent B (0.1% formic acid in acetonitrile). The gradient began at 5% solvent B and increased to 35% over 60 minutes, followed by a ramp from 35% to 50% over 15 minutes and a further increase to 85% over 5 minutes. The column was subsequently washed with 85% solvent B for 5 minutes and re-equilibrated with 5% solvent B for 15 minutes. The flow rate was maintained at 300 nL/min throughout the analysis.

Mass spectrometry data were acquired in data-dependent acquisition (DDA) mode using a top-20 method. Full MS scans were collected in the m/z range of 350 to 1650 at a resolution of 70,000, with an automatic gain control (AGC) target of 3 × 10⁶ and a maximum ion injection time of 50 ms. Precursor ions with charges between 2+ and 6+ were selected for fragmentation. MS/MS scans were performed at a resolution of 17,500 with an isolation window of 1.5 m/z, an AGC target of 1 × 10⁵, and a maximum ion injection time of 75 ms. Full MS data were recorded in profile mode, while MS/MS data were collected in centroid mode.

Raw MS data were processed using MaxQuant version 2.0.3.0. Peptide and protein identification was performed against the human reference proteome (UniProt, August 2023 release, including canonical sequences and isoforms), with a false discovery rate (FDR) threshold of ≤1%. Variable modifications included N-terminal acetylation, methionine oxidation, and deamidation of asparagine and glutamine. Carbamidomethylation of cysteine residues was defined as a fixed modification. Key MaxQuant settings included a 1-minute time window for “match between runs” (with matching of unidentified features enabled), a minimum peptide length of six amino acids, and quantification based on both modified and unmodified peptides. The MaxQuant contaminant list was included in the search. All other parameters were kept at default values. Protein quantification was performed using intensity-based absolute quantification (iBAQ). The proteinGroups.txt output file was processed using the process_maxquant script (https://github.com/joerivstrien/process_maxquant). The resulting dataset, comprising eight complexome profiles, was manually curated and analyzed in Microsoft Excel. Protein groups were hierarchically clustered based on abundance patterns using average linkage and absolute correlation in Cluster 3.0. To generate calibration curves for apparent molecular mass, known human membrane and water-soluble protein complexes were used as standards. Individual complexome profiles were normalized to the total iBAQ intensity of proteins annotated as nuclear in UniProt. Further normalization was applied by scaling to the maximum iBAQ value across all slices for each protein group to derive relative abundance profiles. For more focused analysis, specific profile segments were renormalized within defined mass ranges. Protein complex abundance was compared using the area under the curve (AUC) method. Data visualization, including heatmaps and line plots, was performed using Microsoft Excel.

The Mass spectrometry raw files as well as protein identification and quantification data have been deposited to the ProteomeXchange Consortium (http://proteomecentral.proteomexchange.org) via the PRIDE partner repository (Wang *et al*, 2012) (Perez-Riverol *et al*, 2025)with the dataset identifier PXD062936.

### Lipid order assay

We added 1.5×10^5^ Jurkat T cells in 200 µl PBS to a slide and sedimented them by centrifugation at 450 rpm for 7 min in a cytospin 4 device. The cells were briefly washed with PBS and then incubated for 10 min with 10 nM of MemGlow NR12A Membrane Polarity Probe before imaging at > 585 nm (lipid disorder, Ld) and < 585 nm (lipid order, Lo) using an Axio Observer.Z1/7 confocal microscope with a plan-apochromat 40×/1.4 Oil DIC (UV) VIS-IR M27 objective at room temperature. Images were airyscan-processed before analysis as previously described (Michelis *et al*, 2022). Lipid order was determined by the Lo/Ld ratio (550–600 nm/600–650 nm) with Fiji software and a script provided by Dr. Megan Palmer (Pathobiochemistry, University Clinic Frankfurt, Germany). Representative images were generated using the RatioIoJ plugin for ImageJ.

### Colon organ-on-chip T cell recruitment assay

For basolateral recruitment of shNC and shCerS3 Jurkat T cells into the colon organ-on-chip, S-1 chips were prepared with Caco-2 cells in the upper channel and HUVECs in the lower channel and incubated in the Zoë-CM2TM Culture Module system. The upper channel was perfused with Caco-2 medium (DMEM advanced with 1% P/S and initially 20% FBS, reduced to 10% FBS when 3D structure was formed). The lower channel was perfused with ECBM lacking glutamine but containing hydrocortisone, heparin, EGF, VEGF, bFGF and R3-IGF-1, and also supplemented with 1% P/S and initially 2% FBS, reduced to 0.5% FBS when a monolayer formed. The flow rate was 30 µl/h (10% stretch, 0.15 Hz). When the Caco-2 cells formed villi-like 3D structures, the upper channel was perfused with medium containing an inflammatory bowel disease (IBD) chemokine cocktail (IP10, MIP-3α, MEC, GPR15L, TECK, MCP-1, SDF-α and MIP-3β, each at 100 ng/ml) and the bottom channel was perfused with medium containing 50 ng/ml TNFα for 24 h. We then stained 4×10^6^ shNC or shCerS3 Jurkat T cells per chip with the fluorescent dye PKH26 and resuspended the cells in buoyancy medium (1×10^6^ cells/ml in 49.2% v/v Percoll and 0.8% Gelzan and 50% 2× RPMI medium. Each chip was perfused with either 4 ml shNC or shCerS3 Jurkat T cells in buoyancy medium in the bottom channel and 4 ml Caco-2 medium with 10% FBS in the top channel at 1000 µl/h for 4 h. Chips were then incubated with ECBM (+0.5% FBS) and Caco-2 medium (+10% FBS) at 30 µl/h for 72 h. Z-stack images were collected using an Axio Primovert inverted microscope and Plan-Achromat 4x/0.10 objective. T cell positions were determined using the 3D object counter plugin for ImageJ2/Fiji and a script provided by Emulate. Dot plots and positions within the chip were analyzed using the ICR_sClustering.py python script also provided by Emulate.

### Isolation of membrane fractions via sucrose gradient centrifugation

We harvested 2×10^8^ cells and washed them twice with 25 mM Tris/HCl, 140 mM NaCl (pH 7.5). The pellets were lysed in 1 ml 25 mM Tris/HCl, 140 mM NaCl (pH 8) containing 1% (w/v) Triton X-100, 1 mM EDTA, 1 mM PMSF and 1 mM Na_3_Vo_4_, and incubated for 1 h on ice. After centrifugation (15 min, 10,000 g, 4 °C), 1 ml of the supernatant was mixed with 900 µl 90% sucrose in 25 mM Tris/HCl, 140 mM NaCl (pH 7.5) and layered with 4 ml 30% sucrose and 4 ml 5% sucrose. The samples were then centrifuged at 36,000 rpm without brake for 22 h at 4 °C using a Sorvall Discovery 90SE, and nine 1-ml fractions (I–IX) were collected and passed through Sephadex G25 columns to remove sucrose prior to western blot analysis, LC-MS/MS and LC-HRMS.

## Statistical analysis

We used GraphPad Prism for statistical analysis. Data are presented as means ± standard errors (SEM) with a significance level of 95% and (adjusted) p-values of *p < 0.05, **p < 0.01, ***p < 0.001 or ****p < 0.0001. Data from two independent samples were compared using unpaired, two-tailed t-tests whereas dependent samples were compared using paired t-tests, each with a 95% confidence interval. Statistical significance between groups of more than two independent datasets was determined by one-way or two-way analysis of variance (ANOVA) followed by post hoc Tukey’s, Dunnett’s or Šidák’s multiple comparison tests or an uncorrected Fisher’s least significant difference (LSD) comparison, as appropriate. Differences in data collected over a period of time were analyzed by the comparison of areas under the curves (AUC).

## Acknowledgments

We thank Rahmat Mojaradfar for assistance with LC-MS/MS analysis and Richard M. Twyman for reviewing the manuscript.

We thank the Biological Resources Branch (BRB), Developmental Therapeutics Program (DTP), Division of Cancer Treatment and Diagnosis (DCTD), National Cancer Institute (NCI) (Frederick, USA) for providing recombinant IL-2, IL-7 and IL-15.

## Author Contributions

Conceptualization: JCH, SG

Methodology: JCH, KS, KB, NM, LH, PVW, DT, RG, PG, IW, RS, LV, BA, MM, MP, FS,

Investigation: JCH, LH, DT, IW, Visualization: JCH, MM, IW, SG

Funding acquisition: SG, DMH, BB, AW, GG Project administration: SG, JCH Supervision: SG, JCH

Writing – original draft: SG, JCH, IW, LS, DT, AW, PG

Writing – review & editing: SG, JCH, LH, DT, RG, PG, IW, RS, DMH, MP, BB, AW, GG

---

**Summary Figure.**
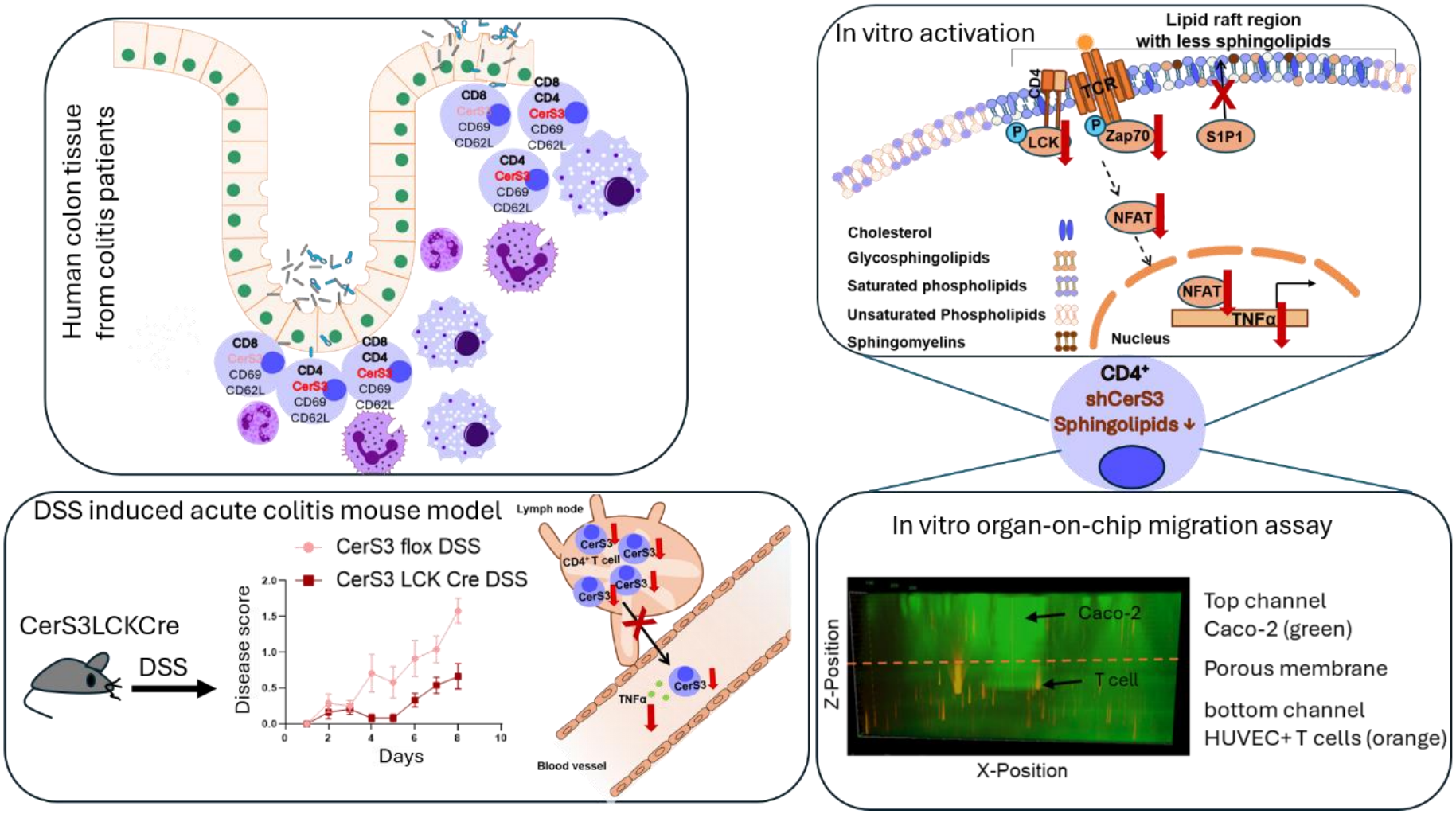
CerS3 is highly abundant in CD4+ T cells in colon tissue from patients with colitis. Downregulation of CerS3 in human CD4+ cells impairs TCR-mediated activation, reduces cytokine release and inhibits migration. Knocking down CerS3 in T cells inhibits severe DSS-induced colitis in mice.

**Fig. S1:**
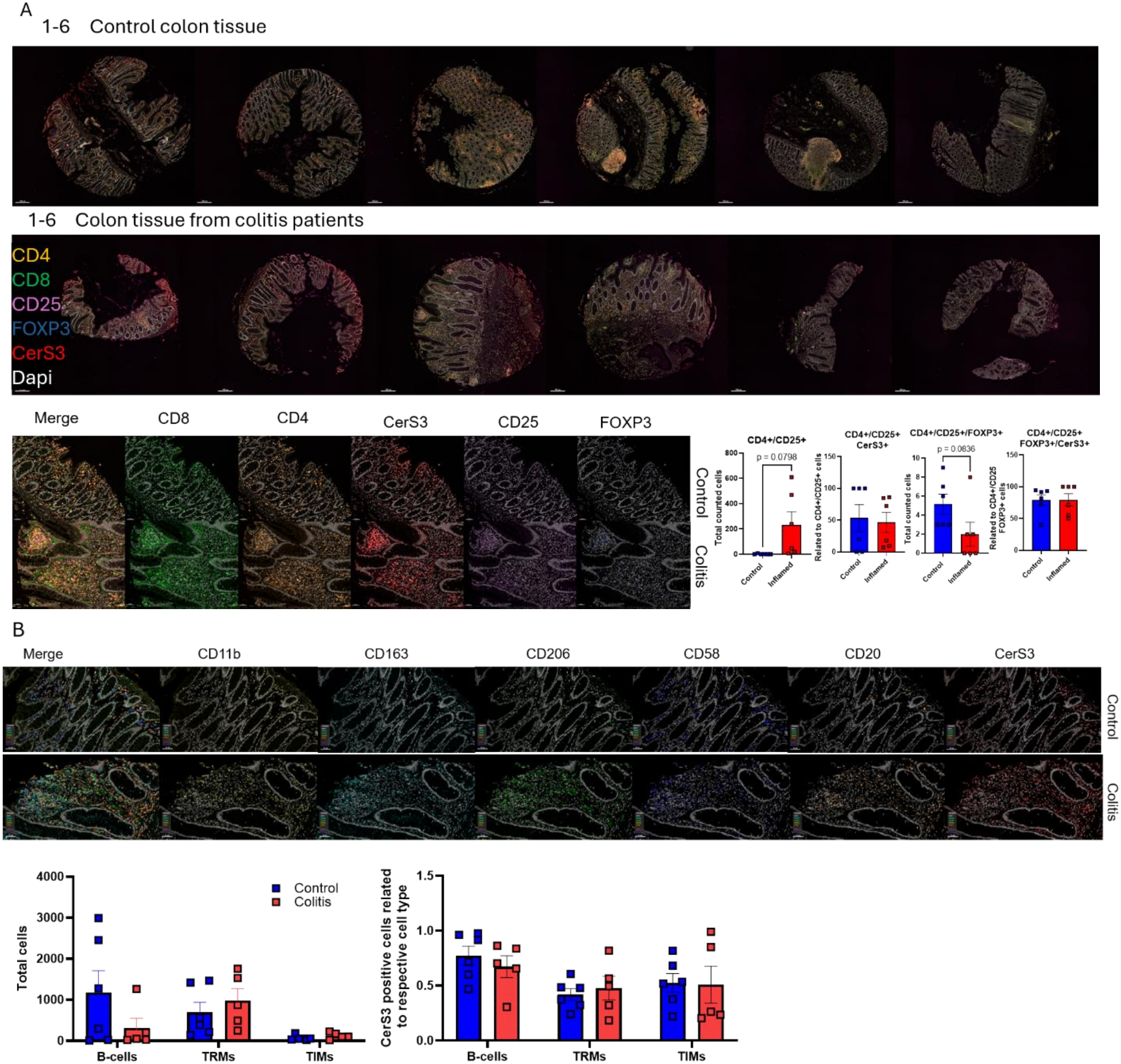
Immune cell subpopulations in control and inflamed colon tissue from CU patients. **A)** T cell subpopulation: Merged overview about the whole tissue punches from the tissue array (TA) CO245B (BioCat, Heidelberg, Germany) and zoom-in picture stained with the T cell markers CD8 (green), CD4 (yellow) CerS3 (red), CD25 (magenta), FOXP3 (blue). Nuclei were counterstained with DAPI (white). Calculated are the total amount of the cells in each punch and the CerS3 positive cells in relation to the respective subgroup. **B)** B-cell and myelogenous cell in control and inflamed colon tissue from CU patients. The tissue array (TA) CO245B (BioCat, Heidelberg, Germany) was stained with the cell markers CD163 (turquoise), CD206 (green), CD11b (yellow), CD20 (orange), CD58 (blue), DAPI (white) and CerS3 (red). The merged pictures show the tissue structure and co-localization of different markers. Total amount of B-cells, TRMs (tissue resident macrophages) and TIMs (tissue infiltrating macrophages) in control (n=6) and inflamed colon tissue from CU (n=5) patients and the CerS3 positive cells in relation to the respective subgroup. B-cells are identified by CD20^+^.TRMs are CD68^+^/CD163^+^/CD206^+^, and TIMs are identified with the cell markers CD11b^+^/CD68^+^. Data are means ± SEM. Statistical significance was determined by Mixed-effects model (REML), alpha was set to 0.05, and Sidak’s multiple comparisons test.

**Fig. S2:**
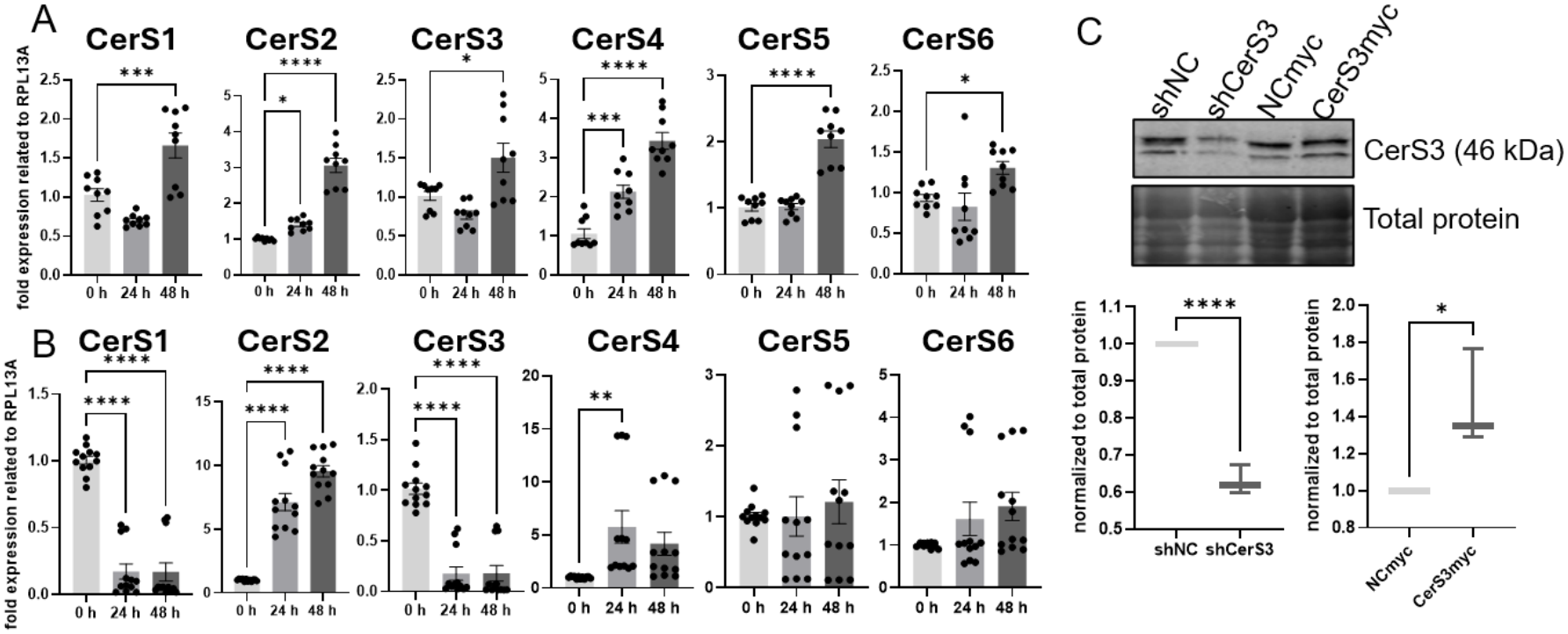
CerS expression in in human primary CD4+ (A), CD8+ (B) and Jurkat (C) T cells. A/B): Human CD4+ and CD8+ T cells were isolated from whole blood and stimulated for 24h or 48 h with IL2, CD3/CD28/CD2-beads. Thereafter, RNA was isolated and CerS expression determined by RT-PCR. C) Jurkat cells were either treated with shCerS3 containing lentivirus or with an expression plasmid containing the myc-tagged CerS3-cDNA. CerS3 protein expression was detected by Western Blot and quantified in relation to total protein.

**Fig. S3:**
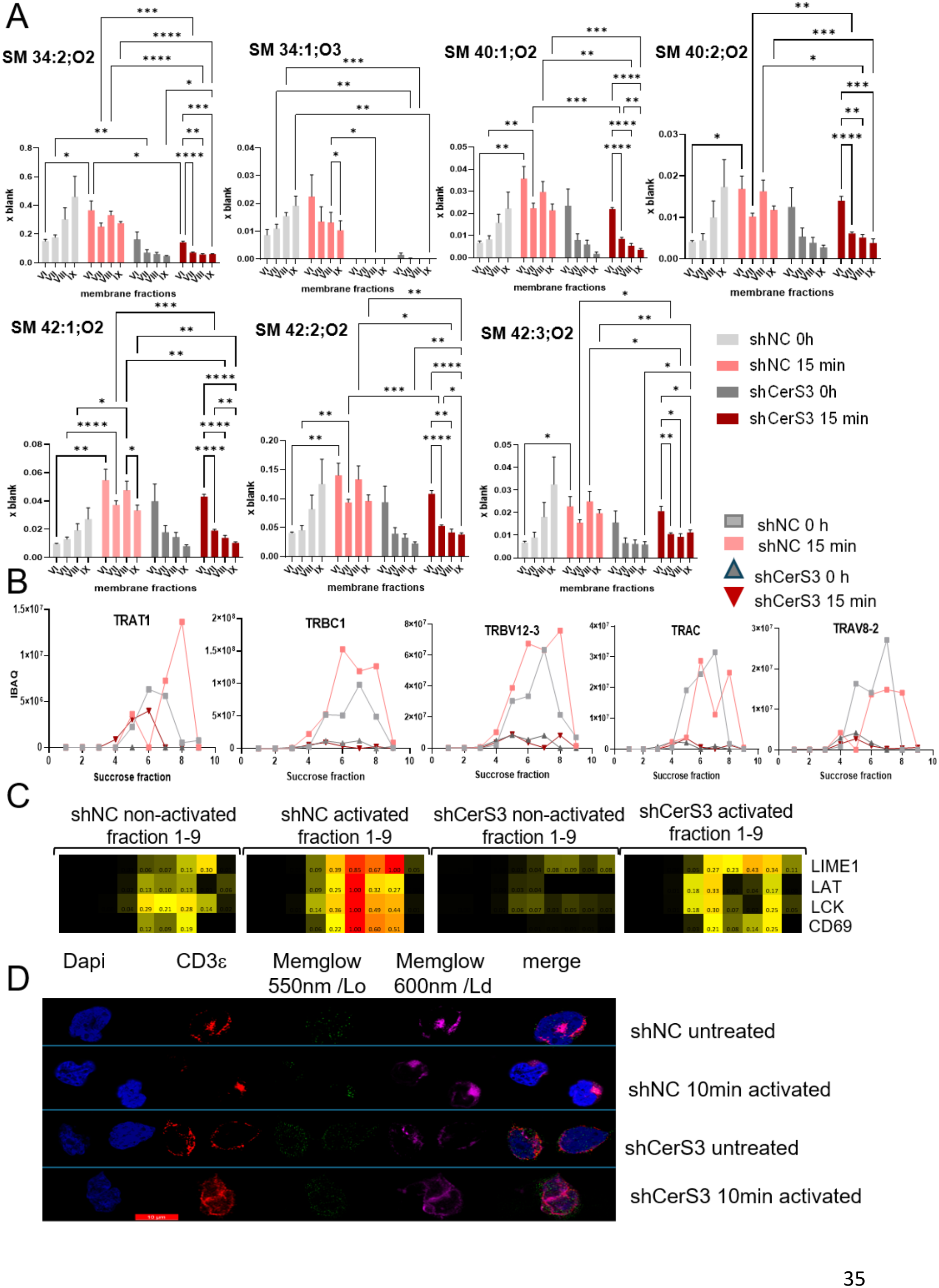
Sphingomyeline and membrane receptor expression in sucrose gradient fractions of activated and non activated Jurkat shNC and Jurkat shCerS3 cells. A) Sphingomyelin content of membrane fractions from shCerS3 Jurkat T cells. The relative sphingomyelin (SM) content of membrane fractions VI–IX from non-activated and activated shNC and shCerS3 Jurkat T cells was measured by LC-HRMS. Data are means ± SEM, n = 3 measured in triplicate (for shNC 0h, n = 2 measured in triplicate). Statistical significance was determined by one-way or two-way ANOVA and Tukey’s post hoc test or an unpaired t-test (*p < 0.05, **p < 0.01, ***p < 0.001, ****p < 0.0001). B) TCR subdomains (TRAT1; T cell receptor-associated transmembrane adapter 1, TRBC1; T cell receptor beta constant 1, TRBV12-3; T cell receptor beta variable 12-3, TRAC; T cell receptor alpha constant, TRAV8-2; T cell receptor alpha variable 8-2) and TCR associated proteins (LIME1; Lck interacting transmembrane adaptor 1, LAT; linker for activation of T cells, LCK; lymphocyte cell-specific protein-tyrosine kinase) relative expression level in sucrose gradient membrane fractions (I–IX) of non-activated and activated (15 min) shCerS3 and shNC cells, detected by LC-MS/MS. C) Heat map of TCR associated proteins and CD69 expression in sucrose gradient fractions in activated and non-activated Jurkat shNC and shCerS3 cells. Lck Interacting Transmembrane Adaptor 1 (LIME1), Linker for Activation of T (LAT), Lymphocyte-specific protein tyrosine kinase (Lck), CD69 activation marker relative expression level in sucrose gradient membrane fractions (I–IX) of non-activated and activated (15 min) shCerS3 and shNC cells, detected by LC-MS/MS. D) Immunohistochemical staining of CD3ε, using an anti CD3ε-antibody and anti-rabbit IRDye680 antibody and MemGlow NR12A Membrane Polarity Probe at 550 nm (green) or 600 nm (pink). DAPI (blue) was used as a nuclear counterstain. Jurkat shNC and shCerS3 cells were left unstimulated or stimulated with IL-2 and CD2/CD3/CD28 beads for 10 min. Images were captured using a Stellaris 8 confocal microscope with a 40x objective.

**Fig. S4:**
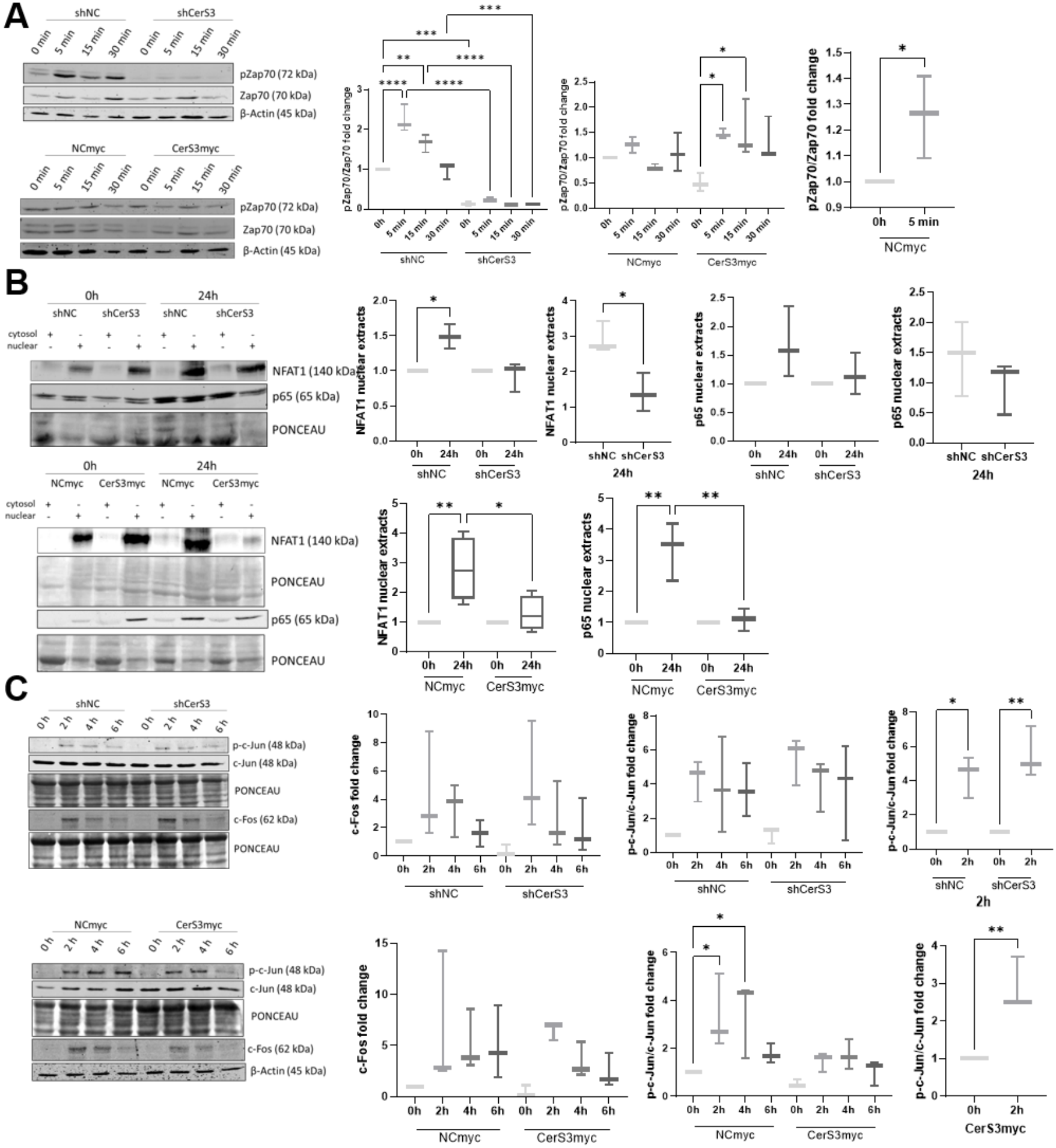
TCR signaling, transcription factor activation and chemokine receptor expression in shCerS3 and CerS3-overexpressing Jurkat T cells. The shCerS3 and control (shNC) and CerS3myc and control (NCmyc) Jurkat T cells were stimulated with CD2/3/28 activation beads and IL-2. A) shNC, shCerS3, CerS3myc and NCmyc cells were stimulated for 5, 15 and 30 min and whole protein was used for western blots. Zap70 phosphorylation was normalized to total Zap70 protein and β-actin. B) shNC, shCerS3, CerS3myc and NCmyc cells were stimulated for 24 h and nuclear and cytosolic extracts were isolated for the analysis of NFAT1 and p65 (NFκB) by western blot. C) shNC, shCerS3, CerS3myc and NCmyc cells were stimulated for 2, 4 and 6 h and total protein extracts were isolated for the analysis of c-Jun phosphorylation and c-Fos by western blot. Protein quantities were normalized against β-actin, total protein or Ponceau S staining (indicated in the blots). Data are means ± SEM, n = 3. Statistical significance was determined by one-way ANOVA and Tukey’s post hoc test, Dunnett’s multiple comparisons test, or an unpaired t-test (*p < 0.05, **p < 0.01, ***p < 0.001, ****p < 0.0001).

**Fig. S5.**
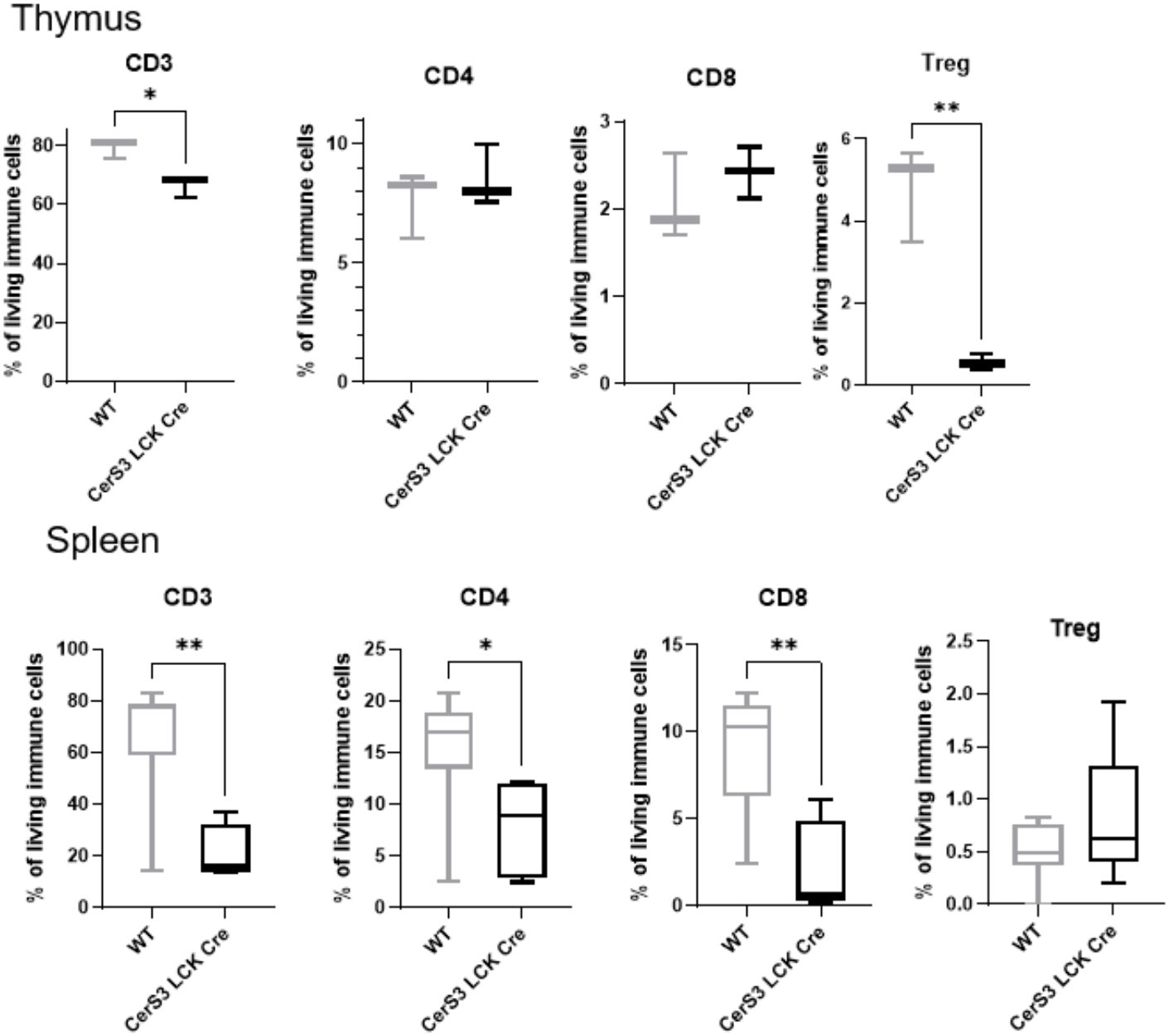
T cell subsets in thymus and spleen of untreated CerS3flox and CerS3 LCKCre mice. Immune cells were obtained from spleen and thymus tissue by mechanical disruption of the tissue. The FACS gating strategy is depicted in Fig. S6B. Data are shown as min to max box blots. Statistical significance was determined by an unpaired t-test (*p < 0.05, **p < 0.01).

**Figure S6.**
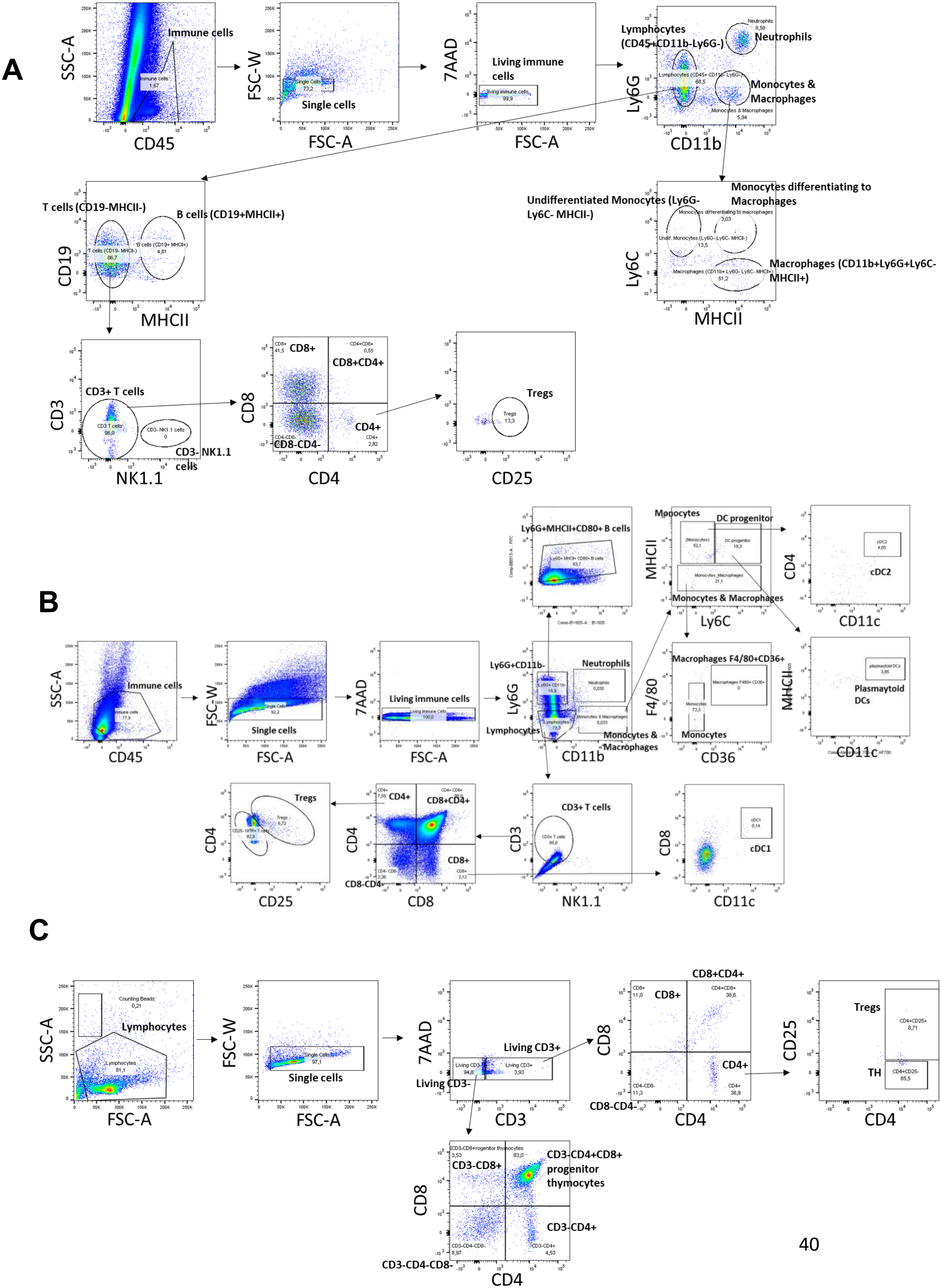
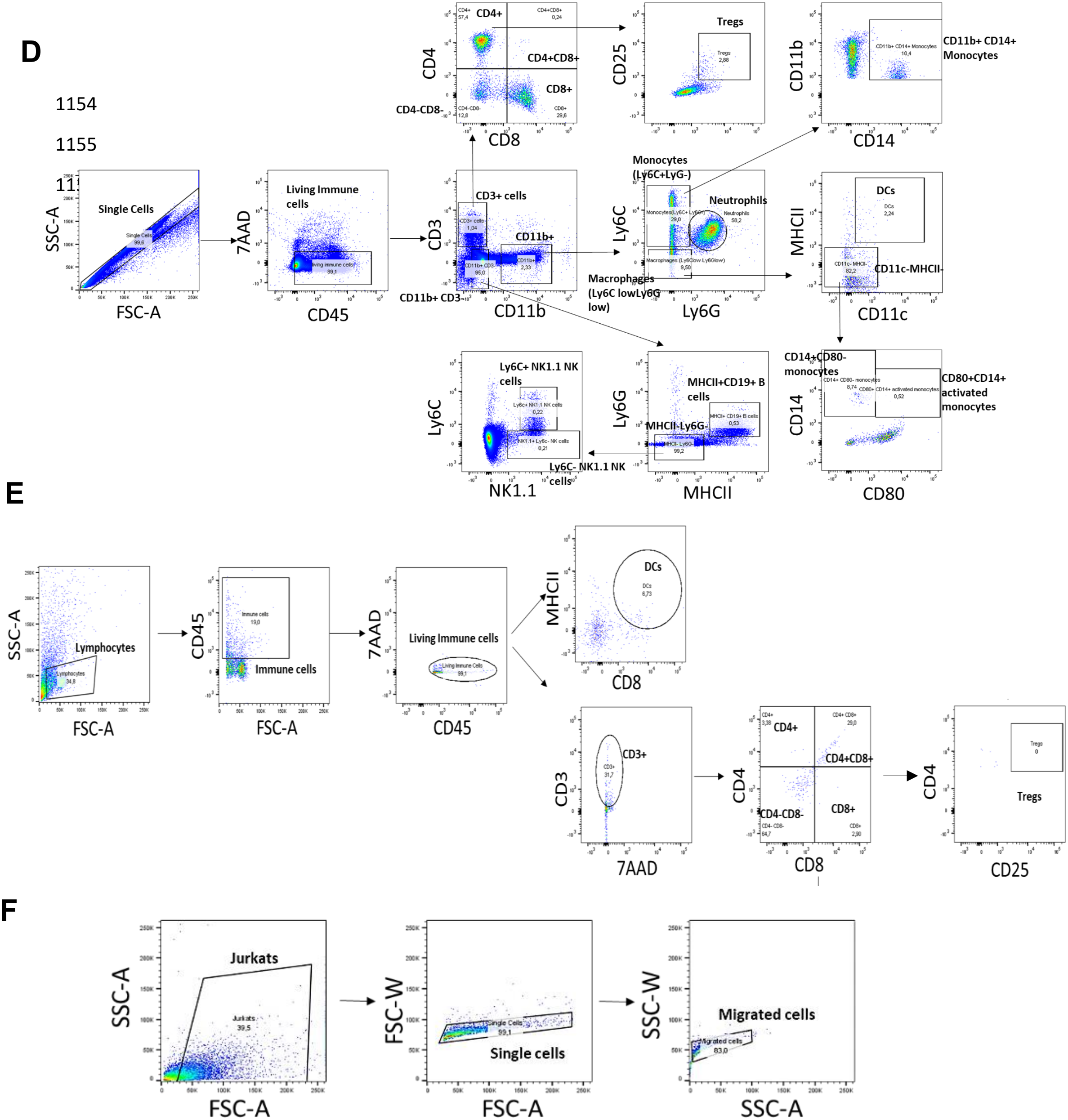
Gating strategies for different flow cytometry methods. A) Gating strategy for immune cell populations in the IEL and lamina propria. B) Gating strategy for immune cell populations in the thymus. C) Gating strategy for the differentiation of murine T cells. D) Gating strategy for immune cell populations in the blood. E) Gating strategy for immune cell populations in the lymph nodes. F) Gating strategy for migration assays.

**Table S1.** P-values representing sphingolipid levels in stimulated Jurkat shNC and shCerS3 cells. All values are normalized to shNC 0h. Statistical significance was determined by one-way ANOVA with Tukey’s post hoc analysis (*p < 0.05, **p < 0.01, ***p < 0.001, ****p < 0.0001). Data under the detection limit were not evaluated. All group sizes: n = 3.

| **Sphingolipids** | **shNC 24h** | **shNC 48h** | **shCerS3 0h** | **shCerS3 24h** | **shCerS3 48h** |
|---|---|---|---|---|---|
| **Cer 18:0;O2/16:0** | 0.8854 | 0.0299 | 0.0063 | 0.0002 | 0.0031 |
| **Cer 18:0;O2/18:0** | 0.5898 | 0.145 | 0.0225 | 0.0225 | 0.0225 |
| **Cer 18:0;O2/24:0** | 0.1434 | 0.0538 | 0.0187 | 0.0129 | <0.0001 |
| **Cer 18:0;O2/24:1** | 0.9272 | 0.0063 | 0.0308 | 0.006 | 0.0449 |
| **Cer 18:1;O2/14:0** | 0.9999 | 0.5266 | 0.0063 | 0.001 | 0.0047 |
| **Cer 18:1;O2/16:0** | - | - | - | - | - |
| **Cer 18:1;O2/18:0** | 0.0991 | 0.0061 | 0.0352 | 0.0012 | 0.0103 |
| **Cer 18:1;O2/18:1** | 0.3925 | 0.721 | 0.186 | 0.0396 | 0.1521 |
| **Cer 18:1;O2/20:0** | 0.3699 | 0.1387 | 0.1008 | 0.0736 | 0.095 |
| **Cer 18:1;O2/22:0** | 0.0339 | 0.0511 | 0.0603 | 0.0219 | 0.0202 |
| **Cer 18:1;O2/24:0** | 0.2874 | 0.0268 | 0.1856 | 0.0144 | 0.0971 |
| **Cer 18:1;O2/24:1** | 0.8555 | 0.007 | 0.0757 | 0.0013 | 0.0436 |
| **HexCer 18:1;O2/16:0** | 0.033 | 0.1448 | 0.0752 | 0.0234 | 0.2835 |
| **HexCer 18:1;O2/18:0** | 0.018 | 0.2693 | 0.0985 | 0.0032 | 0.0802 |
| **HexCer 18:1;O2/18:1** | 0.0267 | 0.4612 | 0.8802 | 0.6543 | 0.263 |
| **HexCer 18:1;O2/24:1** | 0.1107 | 0.028 | 0.0967 | 0.0098 | 0.3839 |
| **Hex2Cer 18:1;O2/16:0** | 0.9999 | 0.5171 | 0.019 | 0.0107 | 0.0554 |
| **Hex2Cer 18:1;O2/18:0** | 0.0633 | 0.1888 | 0.2297 | 0.0438 | 0.1305 |
| **Hex2Cer 18:1;O2/18:1** | 0.5386 | 0.4634 | 0.0187 | 0.0187 | 0.0187 |
| **Hex2Cer 18:1;O2/24:0** | 0.9962 | 0.4812 | 0.198 | 0.0716 | 0.6013 |
| **Hex2Cer 18:1;O2/24:1** | 0.4074 | 0.5057 | 0.0307 | 0.0093 | 0.0389 |

**Table S2.** P-values representing sphingolipid levels in stimulated Jurkat NCmyc and CerS3myc cells. All values are normalized to NCmyc 0h. Statistical significance was determined by one-way ANOVA with Tukey’s post hoc analysis (*p < 0.05, **p < 0.01, ***p < 0.001, ****p < 0.0001). Data under the detection limit were not evaluated. All group sizes: n = 3.

| **Sphingolipids** | **NCmyc 24h** | **NCmyc 48h** | **CerS3myc 0h** | **CerS3myc 24h** | **CerS3myc 48h** |
|---|---|---|---|---|---|
| **Cer 18:0;O2/16:0** | - | - | - | - | - |
| **Cer 18:0;O2/24:0** | 0.9431 | 0.0062 | 0.0002 | 0.0144 | 0.0262 |
| **Cer 18:0;O2/24:1** | 0.3203 | 0.7237 | 0.0016 | 0.0142 | 0.0205 |
| **Cer 18:1;O2/14:0** | 0.3886 | 0.706 | 0.0398 | 0.405 | 0.4566 |
| **Cer 18:1;O2/16:0** | 0.525 | 0.9999 | 0.525 | 0.525 | 0.525 |
| **Cer 18:1;O2/18:0** | 0.3422 | 0.9919 | 0.0036 | 0.0028 | 0.0091 |
| **Cer 18:1;O2/20:0** | 0.3548 | 0.9689 | 0.003 | 0.0246 | 0.0368 |
| **Cer 18:1;O2/22:0** | 0.2255 | 0.9999 | 0.0029 | 0.001 | 0.0089 |
| **Cer 18:1;O2/24:0** | 0.0928 | 0.775 | 0.0056 | 0.0154 | 0.0316 |
| **Cer 18:1;O2/24:1** | 0.0962 | 0.862 | 0.0004 | 0.0083 | 0.0227 |
| **HexCer 18:1;O2/16:0** | 0.0354 | 0.94 | 0.6828 | 0.6953 | >0.9999 |
| **HexCer 18:1;O2/18:0** | 0.063 | >0.9999 | 0.1536 | 0.0227 | 0.2797 |
| **HexCer 18:1;O2/18:1** | 0.5341 | 0.9375 | 0.5725 | 0.4216 | 0.2893 |
| **HexCer 18:1;O2/24:1** | 0.0486 | 0.9953 | 0.9342 | 0.0142 | 0.1708 |
| **Hex2Cer 18:1;O2/16:0** | 0.4883 | 0.0962 | 0.2665 | 0.1434 | 0.3166 |
| **Hex2Cer 18:1;O2/18:0** | 0.266 | 0.0471 | 0.4429 | 0.7128 | 0.236 |
| **Hex2Cer 18:1;O2/18:1** | 0.1139 | 0.0025 | 0.0571 | 0.0571 | 0.0571 |
| **Hex2Cer 18:1;O2/24:0** | 0.5622 | 0.3476 | 0.0629 | 0.5834 | 0.7809 |
| **Hex2Cer 18:1;O2/24:1** | 0.1697 | 0.176 | 0.9089 | 0.2981 | 0.9479 |

**Table S3:**
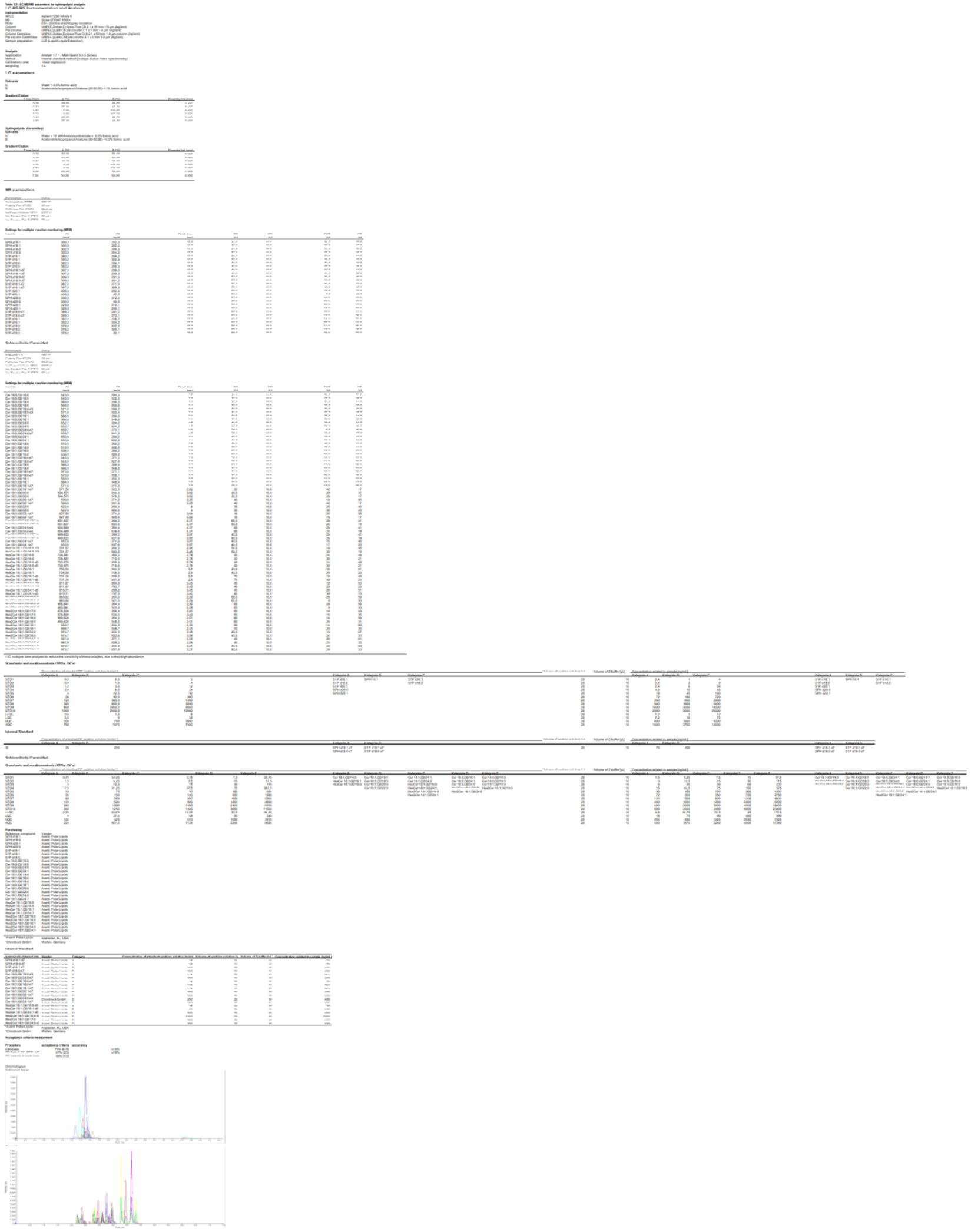
LC-MS/MS paramters for sphingolipid analysis.

**Table S4.**
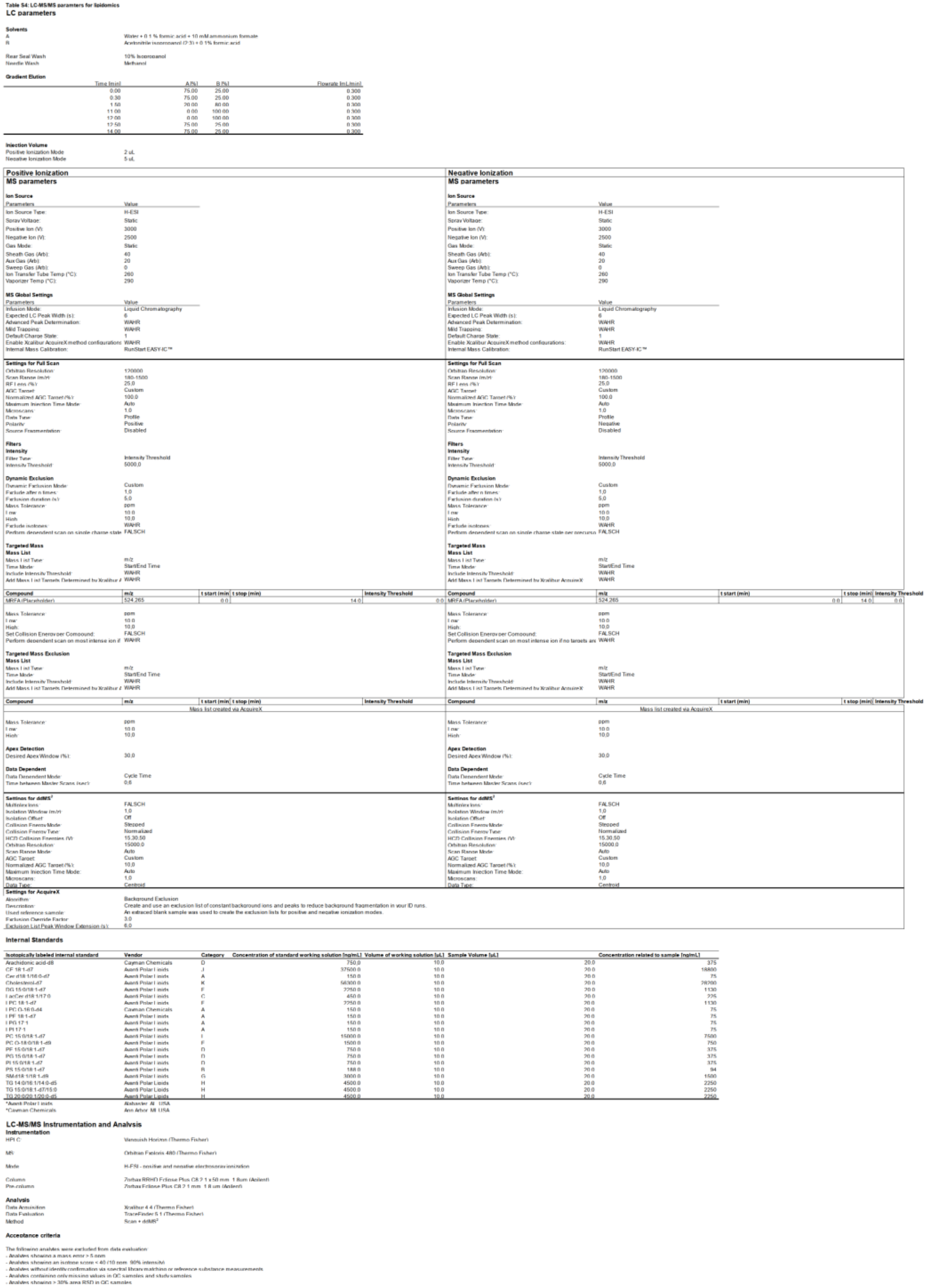
Table S4: LC-MS/MS paramters for lipidomics.

| **LC parameters** |  |  |  |  |  |  |  |  |  |
|---|---|---|---|---|---|---|---|---|---|
| **Solvents** |  |  |  |  |  |  |  |  |  |
| A | Water + 0.1 % formic acid + 10 mM ammonium formate |  |  |  |  |  |  |  |  |
| B | Acetonitrile:isopropanol (2:3) + 0.1% formic acid |  |  |  |  |  |  |  |  |
| Rear Seal Wash | 10% Isopropanol |  |  |  |  |  |  |  |  |
| Needle Wash | Methanol |  |  |  |  |  |  |  |  |
| **Gradient Elution** |  |  |  |  |  |  |  |  |  |
| Time [min] | A [%] | B [%] | Flowrate [mL/min] |  |  |  |  |  |  |
| 0.00 | 75.00 | 25.00 | 0.300 |  |  |  |  |  |  |
| 0.30 | 75.00 | 25.00 | 0.300 |  |  |  |  |  |  |
| 1.50 | 20.00 | 80.00 | 0.300 |  |  |  |  |  |  |
| 11.00 | 0.00 | 100.00 | 0.300 |  |  |  |  |  |  |
| 12.00 | 0.00 | 100.00 | 0.300 |  |  |  |  |  |  |
| 12.50 | 75.00 | 25.00 | 0.300 |  |  |  |  |  |  |
| 14.00 | 75.00 | 25.00 | 0.300 |  |  |  |  |  |  |
| **Injection Volume** |  |  |  |  |  |  |  |  |  |
| Positive Ionization Mode | 2 µL |  |  |  |  |  |  |  |  |
| Negative Ionization Mode | 5 µL |  |  |  |  |  |  |  |  |
| **Positive Ionization** |  |  |  |  | **Negative Ionization** |  |  |  |  |
| **MS parameters** |  |  |  |  | **MS parameters** |  |  |  |  |
| **Ion Source** |  |  |  |  | **Ion Source** |  |  |  |  |
| Parameters | Value |  |  |  | Parameters | Value |  |  |  |
| Ion Source Type: | H-ESI |  |  |  | Ion Source Type: | H-ESI |  |  |  |
| Spray Voltage: | Static |  |  |  | Spray Voltage: | Static |  |  |  |
| Positive Ion (V): | 3000 |  |  |  | Positive Ion (V): | 3000 |  |  |  |
| Negative Ion (V): | 2500 |  |  |  | Negative Ion (V): | 2500 |  |  |  |
| Gas Mode: | Static |  |  |  | Gas Mode: | Static |  |  |  |
| Sheath Gas (Arb): | 40 |  |  |  | Sheath Gas (Arb): | 40 |  |  |  |
| Aux Gas (Arb): | 20 |  |  |  | Aux Gas (Arb): | 20 |  |  |  |
| Sweep Gas (Arb): | 0 |  |  |  | Sweep Gas (Arb): | 0 |  |  |  |
| Ion Transfer Tube Temp (°C): | 260 |  |  |  | Ion Transfer Tube Temp (°C): | 260 |  |  |  |
| Vaporizer Temp (°C): | 290 |  |  |  | Vaporizer Temp (°C): | 290 |  |  |  |
| **MS Global Settings** |  |  |  |  | **MS Global Settings** |  |  |  |  |
| Parameters | Value |  |  |  | Parameters | Value |  |  |  |
| Infusion Mode: | Liquid Chromatography |  |  |  | Infusion Mode: | Liquid Chromatography |  |  |  |
| Expected LC Peak Width (s): | 6 |  |  |  | Expected LC Peak Width (s): | 6 |  |  |  |
| Advanced Peak Determination: | WAHR |  |  |  | Advanced Peak Determination: | WAHR |  |  |  |
| Mild Trapping: | WAHR |  |  |  | Mild Trapping: | WAHR |  |  |  |
| Default Charge State: | 1 |  |  |  | Default Charge State: | 1 |  |  |  |
| Enable Xcalibur AcquireX method configurations | WAHR |  |  |  | Enable Xcalibur AcquireX method configurations: | WAHR |  |  |  |
| Internal Mass Calibration: | RunStart EASY-IC™ |  |  |  | Internal Mass Calibration: | RunStart EASY-IC™ |  |  |  |
| **Settings for Full Scan** |  |  |  |  | **Settings for Full Scan** |  |  |  |  |
| Orbitrap Resolution: | 120000 |  |  |  | Orbitrap Resolution: | 120000 |  |  |  |
| Scan Range (m/z): | 180-1500 |  |  |  | Scan Range (m/z): | 180-1500 |  |  |  |
| RF Lens (%): | 25,0 |  |  |  | RF Lens (%): | 25,0 |  |  |  |
| AGC Target: | Custom |  |  |  | AGC Target: | Custom |  |  |  |
| Normalized AGC Target (%): | 100,0 |  |  |  | Normalized AGC Target (%): | 100,0 |  |  |  |
| Maximum Injection Time Mode: | Auto |  |  |  | Maximum Injection Time Mode: | Auto |  |  |  |
| Microscans: | 1,0 |  |  |  | Microscans: | 1,0 |  |  |  |
| Data Type: | Profile |  |  |  | Data Type: | Profile |  |  |  |
| Polarity: | Positive |  |  |  | Polarity: | Negative |  |  |  |
| Source Fragmentation: | Disabled |  |  |  | Source Fragmentation: | Disabled |  |  |  |
| **Filters** |  |  |  |  | **Filters** |  |  |  |  |
| **Intensity** |  |  |  |  | **Intensity** |  |  |  |  |
| Filter Type: | Intensity Threshold |  |  |  | Filter Type: | Intensity Threshold |  |  |  |
| Intensity Threshold: | 5000,0 |  |  |  | Intensity Threshold: | 5000,0 |  |  |  |
| **Dynamic Exclusion** |  |  |  |  | **Dynamic Exclusion** |  |  |  |  |
| Dynamic Exclusion Mode: | Custom |  |  |  | Dynamic Exclusion Mode: | Custom |  |  |  |
| Exclude after n times: | 1,0 |  |  |  | Exclude after n times: | 1,0 |  |  |  |
| Exclusion duration (s): | 5,0 |  |  |  | Exclusion duration (s): | 5,0 |  |  |  |
| Mass Tolerance: | ppm |  |  |  | Mass Tolerance: | ppm |  |  |  |
| Low | 10.0 |  |  |  | Low | 10.0 |  |  |  |
| High | 10,0 |  |  |  | High | 10,0 |  |  |  |
| Exclude isotopes: | WAHR |  |  |  | Exclude isotopes: | WAHR |  |  |  |
| Perform dependent scan on single charge state | FALSCH |  |  |  | Perform dependent scan on single charge state per precurso | FALSCH |  |  |  |
| **Targeted Mass** |  |  |  |  | **Targeted Mass** |  |  |  |  |
| **Mass List** |  |  |  |  | **Mass List** |  |  |  |  |
| Mass List Type: | m/z |  |  |  | Mass List Type: | m/z |  |  |  |
| Time Mode: | Start/End Time |  |  |  | Time Mode: | Start/End Time |  |  |  |
| Include Intensity Threshold: | WAHR |  |  |  | Include Intensity Threshold: | WAHR |  |  |  |
| Add Mass List Targets Determined by Xcalibur A | WAHR |  |  |  | Add Mass List Targets Determined by Xcalibur AcquireX: | WAHR |  |  |  |
| **Compound** | **m/z** | **t start (min)** | **t stop (min)** | **Intensity Threshold** | **Compound** | **m/z** | **t start (min)** | **t stop (min)** | **Intensity Threshold** |
| MRFA (Placeholder) | 524,265 | 0.0 | 14.0 | 0.0 | MRFA (Placeholder) | 524,265 | 0.0 | 14.0 | 0.0 |
| Mass Tolerance: | ppm |  |  |  | Mass Tolerance: | ppm |  |  |  |
| Low: | 10.0 |  |  |  | Low: | 10.0 |  |  |  |
| High: | 10,0 |  |  |  | High: | 10,0 |  |  |  |
| Set Collision Energy per Compound: | FALSCH |  |  |  | Set Collision Energy per Compound: | FALSCH |  |  |  |
| Perform dependent scan on most intense ion if | WAHR |  |  |  | Perform dependent scan on most intense ion if no targets are | WAHR |  |  |  |
| **Targeted Mass Exclusion** |  |  |  |  | **Targeted Mass Exclusion** |  |  |  |  |
| **Mass List** |  |  |  |  | **Mass List** |  |  |  |  |
| Mass List Type: | m/z |  |  |  | Mass List Type: | m/z |  |  |  |
| Time Mode: | Start/End Time |  |  |  | Time Mode: | Start/End Time |  |  |  |
| Include Intensity Threshold: | WAHR |  |  |  | Include Intensity Threshold: | WAHR |  |  |  |
| Add Mass List Targets Determined by Xcalibur A | WAHR |  |  |  | Add Mass List Targets Determined by Xcalibur AcquireX: | WAHR |  |  |  |
| **Compound** | **m/z** | **t start (min)** | **t stop (min)** | **Intensity Threshold** | **Compound** | **m/z** | **t start (min)** | **t stop (min)** | **Intensity Threshold** |
| Mass list created via AcquireX |  |  |  |  | Mass list created via AcquireX |  |  |  |  |
| Mass Tolerance: | ppm |  |  |  | Mass Tolerance: | ppm |  |  |  |
| Low: | 10.0 |  |  |  | Low: | 10.0 |  |  |  |
| High: | 10,0 |  |  |  | High: | 10,0 |  |  |  |
| **Apex Detection** |  |  |  |  | **Apex Detection** |  |  |  |  |
| Desired Apex Window (%): | 30,0 |  |  |  | Desired Apex Window (%): | 30,0 |  |  |  |
| **Data Dependent** |  |  |  |  | **Data Dependent** |  |  |  |  |
| Data Dependent Mode: | Cycle Time |  |  |  | Data Dependent Mode: | Cycle Time |  |  |  |
| Time between Master Scans (sec): | 0,6 |  |  |  | Time between Master Scans (sec): | 0,6 |  |  |  |
| **Settings for ddMS<sup>2</sup>** |  |  |  |  | **Settings for ddMS<sup>2</sup>** |  |  |  |  |
| Multiplex Ions: | FALSCH |  |  |  | Multiplex Ions: | FALSCH |  |  |  |
| Isolation Window (m/z): | 1,0 |  |  |  | Isolation Window (m/z): | 1,0 |  |  |  |
| Isolation Offset: | Off |  |  |  | Isolation Offset: | Off |  |  |  |
| Collision Energy Mode: | Stepped |  |  |  | Collision Energy Mode: | Stepped |  |  |  |
| Collision Energy Type: | Normalized |  |  |  | Collision Energy Type: | Normalized |  |  |  |
| HCD Collision Energies (V): | 15,30,50 |  |  |  | HCD Collision Energies (V): | 15,30,50 |  |  |  |
| Orbitrap Resolution: | 15000,0 |  |  |  | Orbitrap Resolution: | 15000,0 |  |  |  |
| Scan Range Mode: | Auto |  |  |  | Scan Range Mode: | Auto |  |  |  |
| AGC Target: | Custom |  |  |  | AGC Target: | Custom |  |  |  |
| Normalized AGC Target (%): | 10,0 |  |  |  | Normalized AGC Target (%): | 10,0 |  |  |  |
| Maximum Injection Time Mode: | Auto |  |  |  | Maximum Injection Time Mode: | Auto |  |  |  |
| Microscans: | 1,0 |  |  |  | Microscans: | 1,0 |  |  |  |
| Data Type: | Centroid |  |  |  | Data Type: | Centroid |  |  |  |
| **Settings for AcquireX** |  |  |  |  |  |  |  |  |  |
| Algorithm: | Background Exclusion |  |  |  |  |  |  |  |  |
| Description: | Create and use an exclusion list of constant background ions and peaks to reduce background fragmentation in your ID runs. |  |  |  |  |  |  |  |  |
| Used reference sample: | An extraced blank sample was used to create the exclusion lists for positive and negative ionization modes. |  |  |  |  |  |  |  |  |
| Exclusion Override Factor: | 3.0 |  |  |  |  |  |  |  |  |
| Excluison List Peak Window Extension (s): | 6,0 |  |  |  |  |  |  |  |  |
| **Internal Standards** |  |  |  |  |  |  |  |  |  |
| **Isotopically labeled internal standard** | **Vendor** | **Category** | **Concentration of standard working solution [ng/mL]** | **Volume of working solution [µL]** | **Sample Volume [µL]** | **Concentration related to sample [ng/mL]** |  |  |  |
| Arachidonic acid-d8 | Cayman Chemicals | D | 750,0 | 10,0 | 20.0 | 375 |  |  |  |
| CE 18:1-d7 | Avanti Polar Lipids | J | 37500.0 | 10.0 | 20.0 | 18800 |  |  |  |
| Cer d18:1/16:0-d7 | Avanti Polar Lipids | A | 150.0 | 10.0 | 20.0 | 75 |  |  |  |
| Cholesterol-d7 | Avanti Polar Lipids | K | 56300.0 | 10.0 | 20.0 | 28200 |  |  |  |
| DG 15:0/18:1-d7 | Avanti Polar Lipids | F | 2250.0 | 10.0 | 20.0 | 1130 |  |  |  |
| LacCer d18:1/17:0 | Avanti Polar Lipids | C | 450.0 | 10.0 | 20.0 | 225 |  |  |  |
| LPC 18:1-d7 | Avanti Polar Lipids | F | 2250.0 | 10.0 | 20.0 | 1130 |  |  |  |
| LPC O-16:0-d4 | Cayman Chemicals | A | 150.0 | 10.0 | 20.0 | 75 |  |  |  |
| LPE 18:1-d7 | Avanti Polar Lipids | A | 150.0 | 10.0 | 20.0 | 75 |  |  |  |
| LPG 17:1 | Avanti Polar Lipids | A | 150.0 | 10.0 | 20.0 | 75 |  |  |  |
| LPI 17:1 | Avanti Polar Lipids | A | 150.0 | 10.0 | 20.0 | 75 |  |  |  |
| PC 15:0/18:1-d7 | Avanti Polar Lipids | I | 15000.0 | 10.0 | 20.0 | 7500 |  |  |  |
| PC O-18:0/18:1-d9 | Avanti Polar Lipids | E | 1500.0 | 10.0 | 20.0 | 750 |  |  |  |
| PE 15:0/18:1-d7 | Avanti Polar Lipids | D | 750.0 | 10.0 | 20.0 | 375 |  |  |  |
| PG 15:0/18:1-d7 | Avanti Polar Lipids | D | 750.0 | 10.0 | 20.0 | 375 |  |  |  |
| PI 15:0/18:1-d7 | Avanti Polar Lipids | D | 750.0 | 10.0 | 20.0 | 375 |  |  |  |
| PS 15:0/18:1-d7 | Avanti Polar Lipids | B | 188.0 | 10.0 | 20.0 | 94 |  |  |  |
| SM d18:1/18:1-d9 | Avanti Polar Lipids | G | 3000.0 | 10.0 | 20.0 | 1500 |  |  |  |
| TG 14:0/16:1/14:0-d5 | Avanti Polar Lipids | H | 4500.0 | 10.0 | 20.0 | 2250 |  |  |  |
| TG 15:0/18:1-d7/15:0 | Avanti Polar Lipids | H | 4500.0 | 10.0 | 20.0 | 2250 |  |  |  |
| TG 20:0/20:1/20:0-d5 | Avanti Polar Lipids | H | 4500.0 | 10.0 | 20.0 | 2250 |  |  |  |
| *Avanti Polar Lipids | Alabaster, AL, USA |  |  |  |  |  |  |  |  |
| *Cayman Chemicals | Ann Arbor, MI, USA |  |  |  |  |  |  |  |  |
| **LC-MS/MS Instrumentation and Analysis** |  |  |  |  |  |  |  |  |  |
| **Instrumentation** |  |  |  |  |  |  |  |  |  |
| HPLC: | Vanquish Horizon (Thermo Fisher) |  |  |  |  |  |  |  |  |
| MS: | Orbitrap Exploris 480 (Thermo Fisher) |  |  |  |  |  |  |  |  |
| Mode | H-ESI - positive and negative electrospray ionization |  |  |  |  |  |  |  |  |
| Column | Zorbax RRHD Eclipse Plus C8 2.1 x 50 mm, 1.8µm (Agilent) |  |  |  |  |  |  |  |  |
| Pre-column | Zorbax Eclipse Plus C8 2.1 mm, 1.8 µm (Agilent) |  |  |  |  |  |  |  |  |
| **Analysis** |  |  |  |  |  |  |  |  |  |
| Data Acquisition | Xcalibur 4.4 (Thermo Fisher) |  |  |  |  |  |  |  |  |
| Data Evaluation | TraceFinder 5.1 (Thermo Fisher) |  |  |  |  |  |  |  |  |
| Method | Scan + ddMS<sup>2</sup> |  |  |  |  |  |  |  |  |
| **Acceptance criteria** |  |  |  |  |  |  |  |  |  |
| The following analytes were excluded from data evaluation: |  |  |  |  |  |  |  |  |  |
| - Analytes showing a mass error > 5 ppm |  |  |  |  |  |  |  |  |  |
| - Analytes showing an isotope score < 40 (10 ppm, 90% intensity) |  |  |  |  |  |  |  |  |  |
| - Analytes without identity confirmation via spectral library matching or reference substance measurements |  |  |  |  |  |  |  |  |  |
| - Analytes containing only missing values in QC samples and study samples |  |  |  |  |  |  |  |  |  |
| - Analytes showing > 30% area RSD in QC samples |  |  |  |  |  |  |  |  |  |

**Table S5:** Target list for lipidomics.

| **Compound Name** | **Compound formula** | **m/z** | **Polarity** | **Adduct** | **Charge** | **Retention Time** |
|---|---|---|---|---|---|---|
| AHexCer 56:1;O3 | C62H119NO10 | 1038.89 | Positive | M+H | 1 | 8.95 |
| AHexCer 58:1;O3 | C64H123NO10 | 1066.92 | Positive | M+H | 1 | 9.34 |
| AHexCer 58:2;O3 | C64H121NO10 | 1064.91 | Positive | M+H | 1 | 8.97 |
| AHexCer 60:2;O3 | C66H125NO10 | 1092.94 | Positive | M+H | 1 | 9.38 |
| Cer 18:0;O2/16:0 | C34H69NO3 | 540.535 | Positive | M+H | 1 | 4.94 |
| Cer 18:0;O2/22:0 | C40H81NO3 | 624.629 | Positive | M+H | 1 | 6.69 |
| Cer 18:0;O2/24:0 | C42H85NO3 | 652.66 | Positive | M+H | 1 | 7.26 |
| Cer 18:0;O2/24:1 | C42H83NO3 | 650.645 | Positive | M+H | 1 | 6.7 |
| Cer 18:1;O2/16:0 | C34H67NO3 | 538.519 | Positive | M+H | 1 | 4.76 |
| Cer 18:1;O2/18:0 | C36H71NO3 | 566.551 | Positive | M+H | 1 | 5.26 |
| Cer 18:1;O2/20:0 | C38H75NO3 | 594.582 | Positive | M+H | 1 | 5.9 |
| Cer 18:1;O2/21:0 | C39H77NO3 | 608.598 | Positive | M+H | 1 | 6.23 |
| Cer 18:1;O2/22:0 | C40H79NO3 | 622.613 | Positive | M+H | 1 | 6.47 |
| Cer 18:1;O2/23:0 | C41H81NO3 | 636.629 | Positive | M+H | 1 | 6.78 |
| Cer 18:1;O2/24:0 | C42H83NO3 | 650.645 | Positive | M+H | 1 | 7.07 |
| Cer 18:1;O2/24:1 | C42H81NO3 | 648.629 | Positive | M+H | 1 | 6.48 |
| Cer 18:1;O2/26:0 | C44H87NO3 | 678.676 | Positive | M+H | 1 | 7.58 |
| Cer 18:1;O2/36:10 | C54H87NO3 | 798.676 | Positive | M+H | 1 | 6.2 |
| Cer 18:1;O2/38:10 | C56H91NO3 | 826.707 | Positive | M+H | 1 | 6.8 |
| Cer 18:2;O2/16:0 | C34H65NO3 | 536.504 | Positive | M+H | 1 | 4.11 |
| Cer 18:2;O2/22:0 | C40H77NO3 | 620.598 | Positive | M+H | 1 | 5.98 |
| Cer 18:2;O2/23:0 | C41H79NO3 | 634.613 | Positive | M+H | 1 | 6.27 |
| Cer 18:2;O2/24:1 | C42H79NO3 | 646.613 | Positive | M+H | 1 | 6 |
| Hex2Cer 18:1;O2/16:0 | C46H87NO13 | 862.625 | Positive | M+H | 1 | 4.14 |
| Hex2Cer 18:1;O2/24:0 | C54H103NO13 | 974.75 | Positive | M+H | 1 | 6.13 |
| Hex2Cer 18:1;O2/24:1 | C54H101NO13 | 972.735 | Positive | M+H | 1 | 5.54 |
| HexCer 18:0;O2/18:0 | C42H83NO8 | 730.619 | Positive | M+H | 1 | 4.94 |
| HexCer 18:0;O2/22:0 | C46H91NO8 | 786.682 | Positive | M+H | 1 | 6.08 |
| HexCer 18:0;O2/22:0;O | C46H91NO9 | 802.677 | Positive | M+H | 1 | 6.02 |
| HexCer 18:0;O2/23:0 | C47H93NO8 | 800.697 | Positive | M+H | 1 | 6.38 |
| HexCer 18:0;O2/24:0 | C48H95NO8 | 814.713 | Positive | M+H | 1 | 6.67 |
| HexCer 18:0;O2/24:0;O | C48H95NO9 | 830.708 | Positive | M+H | 1 | 6.64 |
| HexCer 18:1;O2/18:0 | C42H81NO8 | 728.603 | Positive | M+H | 1 | 4.78 |
| HexCer 18:1;O2/18:0;O | C42H81NO9 | 744.598 | Positive | M+H | 1 | 4.68 |
| HexCer 18:1;O2/20:0 | C44H85NO8 | 756.635 | Positive | M+H | 1 | 5.29 |
| HexCer 18:1;O2/20:0;O | C44H85NO9 | 772.63 | Positive | M+H | 1 | 5.17 |
| HexCer 18:1;O2/21:0;O | C45H87NO9 | 786.645 | Positive | M+H | 1 | 5.45 |
| HexCer 18:1;O2/22:0 | C46H89NO8 | 784.666 | Positive | M+H | 1 | 5.84 |
| HexCer 18:1;O2/22:0;O | C46H89NO9 | 800.661 | Positive | M+H | 1 | 5.75 |
| HexCer 18:1;O2/22:1 | C46H87NO8 | 782.65 | Positive | M+H | 1 | 5.66 |
| HexCer 18:1;O2/22:1;O | C46H87NO9 | 798.645 | Positive | M+H | 1 | 5.2 |
| HexCer 18:1;O2/23:0;O | C47H91NO9 | 814.677 | Positive | M+H | 1 | 6.05 |
| HexCer 18:1;O2/23:1 | C47H89NO8 | 796.666 | Positive | M+H | 1 | 5.68 |
| HexCer 18:1;O2/23:1;O | C47H89NO9 | 812.661 | Positive | M+H | 1 | 5.64 |
| HexCer 18:1;O2/24:0 | C48H93NO8 | 812.697 | Positive | M+H | 1 | 6.45 |
| HexCer 18:1;O2/24:0;O | C48H93NO9 | 828.692 | Positive | M+H | 1 | 6.27 |
| HexCer 18:1;O2/24:1 | C48H91NO8 | 810.682 | Positive | M+H | 1 | 5.84 |
| HexCer 18:1;O2/24:1;O | C48H91NO9 | 826.677 | Positive | M+H | 1 | 5.86 |
| HexCer 18:1;O2/24:2 | C48H89NO8 | 808.666 | Positive | M+H | 1 | 5.38 |
| HexCer 18:1;O2/24:2;O | C48H89NO9 | 824.661 | Positive | M+H | 1 | 5.27 |
| HexCer 18:1;O2/25:0;O | C49H95NO9 | 842.708 | Positive | M+H | 1 | 6.58 |
| HexCer 18:1;O2/25:1 | C49H93NO8 | 824.697 | Positive | M+H | 1 | 6.23 |
| HexCer 18:1;O2/25:1;O | C49H93NO9 | 840.692 | Positive | M+H | 1 | 6.24 |
| HexCer 18:1;O2/40:2;O | C64H121NO9 | 1048.91 | Positive | M+H | 1 | 8.87 |
| HexCer 18:1;O2/42:2;O | C66H125NO9 | 1076.94 | Positive | M+H | 1 | 9.24 |
| HexCer 18:2;O2/24:0 | C48H91NO8 | 810.682 | Positive | M+H | 1 | 5.99 |
| ST 27:1;O (Cholesterol) | C27H46O | 369.352 | Positive | M-OH | 1 | 3.88 |
| SM 30:0;O2 | C35H73N2O6P | 649.528 | Positive | M+H | 1 | 3.61 |
| SM 30:1;O2 | C35H71N2O6P | 647.512 | Positive | M+H | 1 | 3.49 |
| SM 32:0;O2 | C37H77N2O6P | 677.559 | Positive | M+H | 1 | 3.96 |
| SM 32:1;O2 | C37H75N2O6P | 675.544 | Positive | M+H | 1 | 3.83 |
| SM 32:2;O2 | C37H73N2O6P | 673.528 | Positive | M+H | 1 | 3.52 |
| SM 33:1;O2 | C38H77N2O6P | 689.559 | Positive | M+H | 1 | 3.99 |
| SM 33:2;O2 | C38H75N2O6P | 687.544 | Positive | M+H | 1 | 3.69 |
| SM 34:0;O2 | C39H81N2O6P | 705.591 | Positive | M+H | 1 | 4.35 |
| SM 34:1;O2 | C39H79N2O6P | 703.575 | Positive | M+H | 1 | 4.18 |
| SM 34:1;O3 | C39H79N2O7P | 719.57 | Positive | M+H | 1 | 4.04 |
| SM 34:2;O2 | C39H77N2O6P | 701.559 | Positive | M+H | 1 | 3.87 |
| SM 35:0;O2 | C40H83N2O6P | 719.606 | Positive | M+H | 1 | 4.54 |
| SM 35:1;O2 | C40H81N2O6P | 717.591 | Positive | M+H | 1 | 4.38 |
| SM 35:2;O2 | C40H79N2O6P | 715.575 | Positive | M+H | 1 | 4.06 |
| SM 36:0;O2 | C41H85N2O6P | 733.622 | Positive | M+H | 1 | 4.8 |
| SM 36:1;O2 | C41H83N2O6P | 731.606 | Positive | M+H | 1 | 4.6 |
| SM 36:2;O2 | C41H81N2O6P | 729.591 | Positive | M+H | 1 | 4.25 |
| SM 36:3;O2 | C41H79N2O6P | 727.575 | Positive | M+H | 1 | 3.97 |
| SM 37:1;O2 | C42H85N2O6P | 745.622 | Positive | M+H | 1 | 4.86 |
| SM 37:2;O2 | C42H83N2O6P | 743.606 | Positive | M+H | 1 | 4.46 |
| SM 38:0;O2 | C43H89N2O6P | 761.653 | Positive | M+H | 1 | 5.33 |
| SM 38:1;O2 | C43H87N2O6P | 759.637 | Positive | M+H | 1 | 5.13 |
| SM 38:2;O2 | C43H85N2O6P | 757.622 | Positive | M+H | 1 | 4.71 |
| SM 38:3;O2 | C43H83N2O6P | 755.606 | Positive | M+H | 1 | 4.29 |
| SM 39:1;O2 | C44H89N2O6P | 773.653 | Positive | M+H | 1 | 5.41 |
| SM 39:2;O2 | C44H87N2O6P | 771.637 | Positive | M+H | 1 | 4.94 |
| SM 40:0;O2 | C45H93N2O6P | 789.684 | Positive | M+H | 1 | 5.85 |
| SM 40:1;O2 | C45H91N2O6P | 787.669 | Positive | M+H | 1 | 5.63 |
| SM 40:2;O2 | C45H89N2O6P | 785.653 | Positive | M+H | 1 | 5.19 |
| SM 40:3;O2 | C45H87N2O6P | 783.637 | Positive | M+H | 1 | 4.73 |
| SM 40:4;O2 | C45H85N2O6P | 781.622 | Positive | M+H | 1 | 4.35 |
| SM 41:0;O2 | C46H95N2O6P | 803.7 | Positive | M+H | 1 | 6.17 |
| SM 41:1;O2 | C46H93N2O6P | 801.684 | Positive | M+H | 1 | 5.95 |
| SM 41:2;O2 | C46H91N2O6P | 799.669 | Positive | M+H | 1 | 5.44 |
| SM 41:3;O2 | C46H89N2O6P | 797.653 | Positive | M+H | 1 | 4.95 |
| SM 42:0;O2 | C47H97N2O6P | 817.716 | Positive | M+H | 1 | 6.48 |
| SM 42:0;O3 | C47H97N2O7P | 833.711 | Positive | M+H | 1 | 5.96 |
| SM 42:1;O2 | C47H95N2O6P | 815.7 | Positive | M+H | 1 | 6.16 |
| SM 42:1;O3 | C47H95N2O7P | 831.695 | Positive | M+H | 1 | 5.37 |
| SM 42:2;O2 | C47H93N2O6P | 813.684 | Positive | M+H | 1 | 5.62 |
| SM 42:3;O2 | C47H91N2O6P | 811.669 | Positive | M+H | 1 | 5.19 |
| SM 42:4;O2 | C47H89N2O6P | 809.653 | Positive | M+H | 1 | 4.77 |
| SM 42:5;O2 | C47H87N2O6P | 807.637 | Positive | M+H | 1 | 4.48 |
| SM 43:1;O2 | C48H97N2O6P | 829.716 | Positive | M+H | 1 | 6.51 |
| SM 43:2;O2 | C48H95N2O6P | 827.7 | Positive | M+H | 1 | 5.87 |
| SM 43:3;O2 | C48H93N2O6P | 825.684 | Positive | M+H | 1 | 5.46 |
| SM 44:1;O2 | C49H99N2O6P | 843.731 | Positive | M+H | 1 | 6.89 |
| SM 44:2;O2 | C49H97N2O6P | 841.716 | Positive | M+H | 1 | 6.21 |
| SM 44:3;O2 | C49H95N2O6P | 839.7 | Positive | M+H | 1 | 5.74 |

**Table S6:** Key Resource Table.

| **REAGENT or RESOURCE** | **SOURCE** | **IDENTIFIER** |
|---|---|---|
| **Antibodies** |  |  |
| CD4 rabbit anti-human, EPR6855 | Abcam, Cambridge, UK | Cat#ab133616 |
| Anti-CD3 epsilon antibody [SP7], rabbit anti human, mouse, rat | Abcam, Cambridge, UK | Cat#ab16669 |
| Anti-CD8 alpha, rabbit anti human | Abcam, Cambridge, UK | Cat#ab4055 |
| Anti-FOXP3 antibody [236A/E7], mouse anti human | Abcam, Cambridge, UK | Cat#ab20034 |
| CD25 monoclonal Aantibody (GLLZDMY) | Thermo Fisher Scientific (eBioscience) | Cat#14-0256-82 |
| Anti-CD20 antibody [L26] | Abcam, Cambridge, UK | Cat#ab9475 |
| CD11b/ITGAM (E3J2F) Rabbit Monoclonal anti human | Cell Signaling, Leiden, Netherlands | Ca#48893 |
| Anti-CD163 antibody [EPR19518] | Abcam, Cambridge, UK | Ca#182422 |
| CD206/MRC1 (E2L9N) Rabbit Monoclonal anti human | Cell Signaling, Leiden, Netherlands | Ca#91992 |
| anti-CD44, Rabbit polyclonal anti human | Merck, Sigma-Aldrich, Taufkirchen, Germany | Cat# HPA005785 |
| Anti-CD69 antibody [EPR21814] rabbit monoclonal anti human | Abcam, Cambridge, UK | Cat# ab233396 |
| Anti-CD62L antibody [EPR30513-525] rabbit monoclonal anti human | Abcam, Cambridge, UK | Cat# ab324590 |
| CD68, PG-M1, monoclonal mouse anti human | Agilent , Santa Clara, CA, USA | Cat #M087601-2 |
| PE-CF594 Hamster Anti-Mouse CD3e | BD Biosciences (BD Pharmingen), Heidelberg, Germany | Cat#562286 |
| BV711 Rat Anti-Mouse CD4 | BD Biosciences (BD Pharmingen), Heidelberg, Germany | Cat#563050 |
| CD8a Monoclonal Antibody (53-6.7), Super Bright 645, eBioscience | Thermo Fisher Scientific (eBioscience) | Cat#64-0081-82 |
| BV510 Rat Anti-CD11b | BD Biosciences (BD Pharmingen), Heidelberg, Germany | Cat#562950 |
| Alexa Fluor 700 Hamster Anti-Mouse CD11c | BD Biosciences (BD Pharmingen), Heidelberg, Germany | Cat#560583 |
| BD Pharmingen PE Rat anti-Mouse CD14 | BD Biosciences (BD Pharmingen), Heidelberg, Germany | Cat#553740 |
| BD Pharmingen APC-H7 Rat anti-Mouse CD19 | BD Biosciences (BD Pharmingen), Heidelberg, Germany | Cat#560143 |
| BD Pharmingen PE-Cy7 Rat Anti-Mouse CD25 | BD Biosciences (BD Pharmingen), Heidelberg, Germany | Cat#552880 |
| BD Pharmingen APC Mouse Anti-Mouse CD36 | BD Biosciences (BD Pharmingen), Heidelberg, Germany | Cat#562744 |
| CD45 Antibody, anti-mouse, VioBlue | Miltenyi Biotec, Bergisch Gladbach, Germany | Cat#130-118-953 |
| BD Pharmingen FITC Hamster Anti-Mouse CD80 | BD Biosciences (BD Pharmingen), Heidelberg, Germany | Cat#553768 |
| BD Pharmingen FITC Rat Anti-Mouse CD357 (GITR) | BD Biosciences (BD Pharmingen), Heidelberg, Germany | Cat#558139 |
| PE/Cyanine7 anti-mouse F4/80 Antibody | BD Biosciences (BD Pharmingen), Heidelberg, Germany | Cat#123114 (100µg) |
| BD Pharmingen APC-Cy7 Rat Anti-Mouse Ly-6G | BD Biosciences (BD Pharmingen), Heidelberg, Germany | Cat#560600 |
| Ly-6C Monoclonal Antibody (HK1.4), PerCP-Cyanine5.5, eBioscience | Thermo Fisher Scientific (eBioscience) | Cat#45-5932-82 |
| BD Horizon BV605 Rat Anti-Mouse I-A/I-E | BD Biosciences (BD Pharmingen), Heidelberg, Germany | Cat#563413 |
| BD Pharmingen PE Mouse Anti-Mouse NK-1.1 | BD Biosciences (BD Pharmingen), Heidelberg, Germany | Cat#557391 |
| PE/Cyanine7 anti-mouse F4/80 Antibody | BioLegend, Fell, Germany | Cat#123113 |
| Goat anti-Rabbit IgG (H+L) Cross-Adsorbed Secondary Antibody, Alexa Fluor 568 | Invitrogen, Toulouse, France | Cat#A11011 |
| Anti-Mouse IgG (whole molecule) F(ab′)2 fragment–Cy3 antibody produced in sheep | SIGMA Aldrich, St. Louis, USA | Cat#C2181 |
| PE/Cyanine7 anti-mouse F4/80 Antibody | BioLegend, Fell, Germany | Cat#123113 |
| Phospho-Zap70 (Tyr319/Tyr352) rabbit mAb | Cell Signaling, Leiden, Netherlands | Cat#2701 |
| Zap70 (L1E5) mouse mAb | Cell Signaling, Leiden, Netherlands | Cat#2709 |
| NFAT1 rabbit | Cell Signaling, Leiden, Netherlands | Cat#4389 |
| NFκB p65 (L8F6) mouse mAb | Cell Signaling, Leiden, Netherlands | Cat#6956 |
| c-Fos (9F6) rabbit mAb | Cell Signaling, Leiden, Netherlands | Cat#2250 |
| Phospho-c-Jun (D47G9) rabbit mAb | Cell Signaling, Leiden, Netherlands | Cat#3270 |
| c-Jun (L70B11) mouse mAb | Cell Signaling, Leiden, Netherlands | Cat#2315 |
| β-Actin (8H10D10) mouse mAb | Cell Signaling, Leiden, Netherlands | Cat#3700 |
| β-Actin (13E5) rabbit mAb | Cell Signaling, Leiden, Netherlands | Cat#4970 |
| CD3ε (D7A6E) rabbit mAb | Cell Signaling, Leiden, Netherlands | Cat#85061 |
| Phospho-LCK (Y505, 2751) rabbit | Cell Signaling, Leiden, Netherlands | Cat#2751 |
| CerS3 (HPA006092) rabbit | SIGMA Aldrich, St. Louis, USA | Cat#HPA006092-100UL |
| P84 (clone 5E10) mouse | Abcam, Cambridge, United Kingdom | Cat#ab487 |
| Flotillin1 (EPR6041) rabbit | Abcam, Cambridge, United Kingdom | Cat#ab133497 |
| S1P1 /EDG1 antibody (A6) mouse | Santa Cruz, Dallas, USA | Cat#sc-48356 |
| Integrin a4 mouse | Proteintech, Martinsried, Germany | Cat#67040-1-Ig |
| Integrin b7 rabbit | Proteintech, Martinsried, Germany | Cat#11328-1-AP |
| IRDye800CW Goat anti-rabbit IgG Secondary antibody | LI-COR Biosciences, Lincoln, USA | Cat#926-32211 |
| IRDye 800CW Donkey anti-Mouse IgG Secondary Antibody | LI-COR Biosiciences, Lincoln USA | Cat#926-32212 |
| IRDye 680RD Donkey anti-Mouse IgG Secondary Antibody | LI-COR Biosciences, Lincoln, USA | Cat#926-68072 |
| IRDye 680RD Donkey anti-Rabbit IgG Secondary Antibody | LI-COR Biosiciences, Lincoln, USA | Cat#926-68073 |
| **Bacterial and virus strains** |  |  |
| GIPZ Human CerS3 V3LHS_ 373185 | dharmacon, Lafayette, USA | Cat#RHS4430-200250648 |
| GIPZ Human CerS3 V2LHS_118759 | dharmacon, Lafayette, USA | Cat#RHS4430-200189668 |
| GIPZ Human CerS3 V3LHS_373183 | dharmacon, Lafayette, USA | Cat#RHS4430-200245388 |
| GIPZ non-silencing lentiviral shRNA control | dharmacon, Lafayette, USA | Cat#RHS4346 |
| LASS3 (CERS3) (NM_178842) Human Tagged ORF Clone | OriGene, Rockville, USA | Cat#RC205511 |
| pCMV6-Entry vector | OriGene, Rockville, USA | Cat#PS100001 |
| Biological samples |  |  |
| Buffy coats | Deutsche Blutspendedienst (University Clinic Frankfurt am Main, Germany) | N/A |
| **Chemicals, peptides, and recombinant proteins** |  |  |
| FcR blocking reagent, mouse | Miltenyi Biotec, Bergisch Gladbach, Germany | Cat#130-092-575 |
| TexMACS medium | Miltenyi Biotec, Bergisch Gladbach, Germany | Cat#130-097-196 |
| Accell siRNA Delivery Medium | Horizon Discovery, Waterbeach, UK | Cat#B-005000-100 |
| Human IL-2 recombinant protein | Biological Resources Branch, National Cancer Institute, Frederick, USA |  |
| Human IL-7 recombinant protein | Biological Resources Branch, National Cancer Institute, Frederick, USA |  |
| PEG-it VPS Kit | SBI System Biosciences, Palo Alto, USA | Cat#LV810A-1 |
| Mouse IFN-γ recombinant protein, PeproTech | Thermo Fisher Scientific, Dreieich, Germany | Cat#315-05-100UG |
| Human IL-15 recombinant protein | Biological Resources Branch, National Cancer Institute, Frederick, USA |  |
| Human TGF-β1 recombinant protein, PeproTech | Thermo Fisher Scientific, Dreieich, Germany | Cat#100-21-10UG |
| ECBM medium kit with supplements | Pelobiotech, Planegg, Germany | Cat#PB-BH-100-9806 & PB-SH-100-2199 |
| Human CXCL10 (IP-10) recombinant protein, PeproTech | Thermo Fisher Scientific, Dreieich, Germany | Cat#300-12-25UG |
| Human CCL20 (MIP-3α) recombinant protein, PeproTech | Thermo Fisher Scientific, Dreieich, Germany | Cat#300-29A-20UG |
| Human MEC (CCL28) recombinant protein, PeproTech | Thermo Fisher Scientific, Dreieich, Germany | Cat#300-57-20UG |
| Human GPR15L recombinant protein, PeproTech | Thermo Fisher Scientific, Dreieich, Germany | Cat#300-71-25UG |
| Human CCL25 (TECK) recombinant protein, PeproTech | Thermo Fisher Scientific, Dreieich, Germany | Cat#300-45-20UG |
| Human CCL2 (MCP-1) recombinant protein, PeproTech | Thermo Fisher Scientific, Dreieich, Germany | Cat#300-04-20UG |
| Human CXCL12 (SDF-1a) recombinant protein, PeproTech | Thermo Fisher Scientific, Dreieich, Germany | Cat#300-28A-10UG |
| Human CCL19 (MIP-3β) recombinant protein, PeproTech | Thermo Fisher Scientific, Dreieich, Germany | Cat#300-29B-20UG |
| PhosphoSafe Extraction Reagent | Merck Millipore, Burlington, USA | Cat#71296-3 |
| cOmplete, Mini, EDTA-free protease inhibitor cocktail | Roche, Mannheim, Germany | Cat#4693159001 |
| Revert 700 total protein stain solution | LI-COR Biosciences, Lincoln, USA | Cat#926-11011 |
| SYBER Select Master Mix | Applied Biosystems, Foster City, USA | Cat#A46109 |
| ORA SEE qPCR Green ROX Master Mix | HighQu, Kraichtal, Germany | Cat#QPD0501 |
| TissueTek O.C.T. solution | Sakura Finetek, Umkirch, Germany | Cat#4583 |
| Aqua-Poly/Mount | Polysciences, Cham, Switzerland | Cat#18606-20 |
| GeneJuice reagent | Sigma, Dreisenhofen, Germany | Cat#70967-5 |
| MemGlow NR12A Membrane Polarity Probe | Cytoskeleton, Denver, USA | Cat#MG07 |
| **Deposited data** |  |  |
| Proteom data | (http://proteomecentral.proteomexchange.org) | PXD |
| **Experimental models: Cell lines** |  |  |
| Jurkat cell line | DSMZ (German Collection of Microorganisms and Cell Cultures) Braunschweig, Germany | ACC 282 |
| Human umbilical vein cord endothelial cells (HUVECs) | Invitrogen, Toulouse, France | C0035C |
| Caco-2 cell line | DSMZ, Braunschweig, Germany | ACC 169 |
| **Experimental models: Organisms/strains** |  |  |
| Mouse: CerS3<sup>fl/fl</sup> | Dr. Roger Sandhoff, DKFZ, Heidelberg, Germany |  |
| Mouse: CerS3<sup>fl/fl</sup>LCK-Cre<sup>+</sup> (CerS3 LCKCre) | This paper |  |
| Mouse: B6.Cg-Tg (Lck-cre) 548Jxm | The Jackson Laboratory, Bar Harbor, USA | Cat#003802 |
| **Oligonucleotides** |  |  |
| Accell siRNA CERS3 (Human) Entrez Gene 204219 SMARTPool | Horizon Discovery, Waterbeach, UK | Cat#E-017860-00-0010 |
| Accell Green non-targeting siRNA | Horizon Discovery, Waterbeach, UK | Cat#D-001950-01-20 |
| **Recombinant DNA** |  |  |
| GIPZ hCerS3 V3LHS_ 373185, V2LHS_118759, V3LHS_373183 | Horizon Discovery, Waterbeach, UK | RHS4430-200189668, RHS4430-200245388, RHS4430-200250648 |
| GIPZ Lentiviral shRNA Control | Horizon Discovery, Waterbeach, UK | RHS4346 |
| NCmyc pCMV6- Entry | Origene, Herford, Germany | NM_001290342 |
| pCMV6-Entry, mammalian vector with C-terminal Myc- DDK Tag | Origene, Herford, Germany | SKU PS100001 |
| **Software and algorithms** |  |  |
| FlowJo v10 | Treestar, Ashland, USA | https://www.bdbiosciences.com/en-de/products/software/flowjo-v10-software |
| BD FACSDiva | BD Biosciences, Heidelberg | https://www.bdbiosciences.com/en-us/products/software/instrument-software/bd-facsdiva-software |
| Image Studio Lite v5.2 | LI-COR Biosciences, Lincoln, USA | https://www.licor.com/bio/image-studio/ |
| Analyst v1.7.1 | Sciex, Darmstadt, Germany | https://sciex.com/support/software-support/software-downloads?campaign=21434547765&content=&keyword=&device=c&matchtype=&adgroupid=&adplacement=&utm_medium=cpc&utm_source=adwords&utm_term=R-S-U-global-german-adwords-account&gad_source=1&gclid=CjwKCAiArva5BhBiEiwA-oTnXRVR5-7SzUcQCZzdnYFuQNDTAD93YM7jogLYCw_07wqLC2oe3EZnNRoCSk4QAvD_BwE |
| Multi Quant v3.0.3 | Sciex, Darmstadt, Germany | https://sciex.com/support/software-support/software-downloads?campaign=21434547765&content=&keyword=&device=c&matchtype=&adgroupid=&adplacement=&utm_medium=cpc&utm_source=adwords&utm_term=R-S-U-global-german-adwords-account&gad_source=1&gclid=CjwKCAiArva5BhBiEiwA-oTnXRVR5-7SzUcQCZzdnYFuQNDTAD93YM7jogLYCw_07wqLC2oe3EZnNRoCSk4QAvD_BwE |
| Xcalibur 4.4 | Thermo Fisher Scientific, Dreieich, Germany | https://www.thermofisher.com/de/de/home/industrial/mass-spectrometry/liquid-chromatography-mass-spectrometry-lc-ms/lc-ms-software/lc-ms-data-acquisition-software/xcalibur-data-acquisition-interpretation-software.html |
| TraceFinder v5.1 | Thermo Fisher Scientific, Dreieich, Germany | https://www.thermofisher.com/de/de/home/industrial/mass-spectrometry/liquid-chromatography-mass-spectrometry-lc-ms/lc-ms-software/lc-ms-data-acquisition-software/tracefinder-software.html |
| MaxQuant v2.0.3.0 | Max-Planck-Institute of Biochemistry | https://maxquant.org/ |
| ImageJ2 Fiji | Schindelin et al. <sup>46</sup> | fiji.sc |
| GraphPad Prism v10.2-0 | GraphPad, Boston, USA | https://www.graphpad.com/ |
| ICR_sClustering.py python script | Emulate, Boston, USA | N/A |
| **Kits and others** |  |  |
| Lamina Propria Dissociation Kit, mouse | Miltenyi Biotec, Bergisch Gladbach, Germany | Cat#130-097-410 |
| StraightFrom Buffy Coat REAlease CD4 MicroBead Kit, human | Miltenyi Biotec, Bergisch Gladbach, Germany | Cat#130-127-149 |
| StraightFrom Buffy Coat REAlease CD8 MicroBead Kit, human | Miltenyi Biotec, Bergisch Gladbach, Germany | Cat#130-127-139 |
| QuadroMACS Separator | Miltenyi Biotec, Bergisch Gladbach, Germany | Cat#130-090-976 |
| T Cell Activation/Expansion Kit, human (CD2/3/28 activation beads) | Miltenyi Biotec, Bergisch Gladbach, Germany | Cat#130-091-441 |
| Mouse T-Activator CD3/28 dynabeads | Gibco, Carlsbad, USA | Cat#11456D |
| BD Cytometric Bead Array (CBA) Human IL-6 Flex Set | BD Biosciences, Heidelberg, Germany | Cat#558276 |
| BD Cytometric Bead Array (CBA) Human IL-17A Flex Set | BD Biosciences, Heidelberg, Germany | Cat#560383 |
| BD Cytometric Bead Array (CBA) Human TNF Flex Set | BD Biosciences, Heidelberg, Germany | Cat#560112 |
| BD Cytometric Bead Array (CBA) Human IFN-γ Flex Set | BD Biosciences, Heidelberg, Germany | Cat#560111 |
| 8 µm pore sterile transwell inserts | Greiner BioOne Frickenhausen, Germany | Cat#662638 |
| 3 µm pore sterile transwell inserts | Greiner BioOne Frickenhausen, Germany | Cat#662630 |
| S1 chip basic research kit | Emulate, Boston, USA | N/A |
| Zoë-CM2TM Culture Module system | Emulate, Boston, USA | N/A |
| Sephadex G25 columns | Cytiva, Marlborough, USA | Cat#17085101 |
| RNeasy Mini Kit (50) | Qiagen, Hilden, Germany | Cat#74104 |
| Verso cDNA Synthesis Kit | Thermo Fisher Scientific, Waltham, USA | Cat#AB1453A |
| Hemacolor kit | Sigma, Dreisenhofen, Germany | Cat#1116740001 |

## References

Arish M, Husein A, Kashif M, Sandhu P, Hasnain SE, Akhter Y, Rub A (2015) Orchestration of membrane receptor signaling by membrane lipids. Biochimie 113: 111–124

Badawy SMM, Okada T, Kajimoto T, Hirase M, Matovelo SA, Nakamura S, Yoshida D, Ijuin T, Nakamura SI (2018) Extracellular alpha-synuclein drives sphingosine 1-phosphate receptor subtype 1 out of lipid rafts, leading to impaired inhibitory G-protein signaling. J Biol Chem 293: 8208–8216

Bazarganipour S, Hausmann J, Oertel S, El-Hindi K, Brachtendorf S, Blumenstein I, Kubesch A, Sprinzl K, Birod K, Hahnefeld L et al (2019) The Lipid Status in Patients with Ulcerative Colitis: Sphingolipids are Disease-Dependent Regulated. J Clin Med 8

Bieberich E (2018) Sphingolipids and lipid rafts: Novel concepts and methods of analysis. Chem Phys Lipids 216: 114–131

Cartier A, Hla T (2019) Sphingosine 1-phosphate: Lipid signaling in pathology and therapy. Science 366

Cibrian D, Sanchez-Madrid F (2017) CD69: from activation marker to metabolic gatekeeper. Eur J Immunol 47: 946–953

Courtney AH, Lo WL, Weiss A (2018) TCR Signaling: Mechanisms of Initiation and Propagation. Trends Biochem Sci 43: 108–123

Das G, Augustine MM, Das J, Bottomly K, Ray P, Ray A (2003) An important regulatory role for CD4+CD8 alpha alpha T cells in the intestinal epithelial layer in the prevention of inflammatory bowel disease. Proc Natl Acad Sci U S A 100: 5324–5329

Dinic J, Riehl A, Adler J, Parmryd I (2015) The T cell receptor resides in ordered plasma membrane nanodomains that aggregate upon patching of the receptor. Scientific reports 5: 10082

Diociaiuti A, Corbeddu M, Rossi S, Pisaneschi E, Cesario C, Condorelli AG, Samela T, Giancristoforo S, Angioni A, Zambruno G et al (2024) Cross-Sectional Study on Autosomal Recessive Congenital Ichthyoses: Association of Genotype with Disease Severity, Phenotypic, and Ultrastructural Features in 74 Italian Patients. Dermatology 240: 397–413

Eckl KM, Tidhar R, Thiele H, Oji V, Hausser I, Brodesser S, Preil ML, Onal-Akan A, Stock F, Muller D et al (2013) Impaired epidermal ceramide synthesis causes autosomal recessive congenital ichthyosis and reveals the importance of ceramide acyl chain length. J Invest Dermatol 133: 2202–2211

Eich C, Manzo C, de Keijzer S, Bakker GJ, Reinieren-Beeren I, Garcia-Parajo MF, Cambi A (2016) Changes in membrane sphingolipid composition modulate dynamics and adhesion of integrin nanoclusters. Scientific reports 6: 20693

El-Hindi K, Brachtendorf S, Hartel JC, Oertel S, Birod K, Merz N, Trautmann S, Thomas D, Weigert A, Schäufele TJ et al (2022) T-Cell-Specific CerS4 Depletion Prolonged Inflammation and Enhanced Tumor Burden in the AOM/DSS-Induced CAC Model. Int J Mol Sci 23

El-Hindi K, Brachtendorf S, Hartel JC, Oertel S, Birod K, Trautmann S, Thomas D, Ulshöfer T, Weigert A, Utermöhlen O et al (2020) Ceramide Synthase 5 Deficiency Aggravates Dextran Sodium Sulfate-Induced Colitis and Colon Carcinogenesis and Impairs T-Cell Activation. Cancers (Basel) 12

Galvan-Pena S, Zhu Y, Hanna BS, Mathis D, Benoist C (2024) A dynamic atlas of immunocyte migration from the gut. Sci Immunol 9: eadi0672

Grosch S, Schiffmann S, Geisslinger G (2012) Chain length-specific properties of ceramides. Prog Lipid Res 51: 50–62

Grynkiewicz G, Poenie M, Tsien RY (1985) A new generation of Ca2+ indicators with greatly improved fluorescence properties. J Biol Chem 260: 3440–3450

Guo X, Yan C, Li H, Huang W, Shi X, Huang M, Wang Y, Pan W, Cai M, Li L et al (2017) Lipid-dependent conformational dynamics underlie the functional versatility of T-cell receptor. Cell Res 27: 505–525

Hannun YA, Obeid LM (2008) Principles of bioactive lipid signalling: lessons from sphingolipids. Nat Rev Mol Cell Biol 9: 139–150

Hannun YA, Obeid LM (2018) Sphingolipids and their metabolism in physiology and disease. Nat Rev Mol Cell Biol 19: 175–191

Hartel JC, Merz N, Grösch S (2022) How sphingolipids affect T cells in the resolution of inflammation. Front Pharmacol 13: 1002915

He HT, Lellouch A, Marguet D (2005) Lipid rafts and the initiation of T cell receptor signaling. Semin Immunol 17: 23–33

Hermann-Kleiter N, Baier G (2010) NFAT pulls the strings during CD4+ T helper cell effector functions. Blood 115: 2989–2997

Hess NJ, Turicek DP, Riendeau J, McIlwain SJ, Contreras Guzman E, Nadiminti K, Hudson A, Callander NS, Skala MC, Gumperz JE et al (2023) Inflammatory CD4/CD8 double-positive human T cells arise from reactive CD8 T cells and are sufficient to mediate GVHD pathology. Sci Adv 9: eadf0567

Hotz A, Kopp J, Bourrat E, Oji V, Sussmuth K, Komlosi K, Bouadjar B, Tantcheva-Poor I, Hellstrom Pigg M, Betz RC et al (2023) Mutational Spectrum of the ABCA12 Gene and Genotype-Phenotype Correlation in a Cohort of 64 Patients with Autosomal Recessive Congenital Ichthyosis. Genes (Basel) 14

Janes PW, Ley SC, Magee AI, Kabouridis PS (2000) The role of lipid rafts in T cell antigen receptor (TCR) signalling. Semin Immunol 12: 23–34

Jennemann R, Rabionet M, Gorgas K, Epstein S, Dalpke A, Rothermel U, Bayerle A, van der Hoeven F, Imgrund S, Kirsch J et al (2012) Loss of ceramide synthase 3 causes lethal skin barrier disruption. Hum Mol Genet 21: 586–608

Kabouridis PS (2006) Lipid rafts in T cell receptor signalling. Mol Membr Biol 23: 49–57

Kumar BV, Ma W, Miron M, Granot T, Guyer RS, Carpenter DJ, Senda T, Sun X, Ho SH, Lerner H et al (2017) Human Tissue-Resident Memory T Cells Are Defined by Core Transcriptional and Functional Signatures in Lymphoid and Mucosal Sites. Cell Rep 20: 2921–2934

Lee M, Lee SY, Bae YS (2023) Functional roles of sphingolipids in immunity and their implication in disease. Exp Mol Med 55: 1110–1130

Li T, Ilano A, Arias-Badia M, Luong D, Chang H, Kwek SS, Allaire K, Chumber A, Sakamoto M, Clark M et al (2026) Functionally heterogeneous intratumoral CD4(+)CD8(+) double-positive T cells can give rise to single-positive T cells. Proc Natl Acad Sci U S A 123: e2506168123

Li Y, Ramírez-Suástegui C, Harris R, Castañeda-Castro FE, Ascui G, Pérez-Jeldres T, Diaz A, Morong C, Giles DA, Chai J et al (2024) Stem-like T cells are associated with the pathogenesis of ulcerative colitis in humans. Nature Immunology 25: 1231–1244

Lietha D, Izard T (2020) Roles of Membrane Domains in Integrin-Mediated Cell Adhesion. Int J Mol Sci 21

Matloubian M, Lo CG, Cinamon G, Lesneski MJ, Xu Y, Brinkmann V, Allende ML, Proia RL, Cyster JG (2004) Lymphocyte egress from thymus and peripheral lymphoid organs is dependent on S1P receptor 1. Nature 427: 355–360

Maul J, Loddenkemper C, Mundt P, Berg E, Giese T, Stallmach A, Zeitz M, Duchmann R (2005) Peripheral and intestinal regulatory CD4+ CD25(high) T cells in inflammatory bowel disease. Gastroenterology 128: 1868–1878

McGeary SE, Lin KS, Shi CY, Pham TM, Bisaria N, Kelley GM, Bartel DP (2019) The biochemical basis of microRNA targeting efficacy. Science 366

Merz N, Schilling K, Thomas D, Hahnefeld L, Grösch S (2025) Cell Labeling with 15-YNE Is Useful for Tracking Protein Palmitoylation and Metabolic Lipid Flux in the Same Sample. Molecules 30

Michelis S, Danglot L, Vauchelles R, Klymchenko AS, Collot M (2022) Imaging and Measuring Vesicular Acidification with a Plasma Membrane-Targeted Ratiometric pH Probe. Anal Chem 94: 5996–6003

Mizutani Y, Kihara A, Igarashi Y (2006) LASS3 (longevity assurance homologue 3) is a mainly testis-specific (dihydro)ceramide synthase with relatively broad substrate specificity. Biochem J 398: 531–538

Molon B, Liboni C, Viola A (2022) CD28 and chemokine receptors: Signalling amplifiers at the immunological synapse. Front Immunol 13: 938004

Mullen TD, Spassieva S, Jenkins RW, Kitatani K, Bielawski J, Hannun YA, Obeid LM (2011) Selective knockdown of ceramide synthases reveals complex interregulation of sphingolipid metabolism. J Lipid Res 52: 68–77

Nakase H, Sato N, Mizuno N, Ikawa Y (2022) The influence of cytokines on the complex pathology of ulcerative colitis. Autoimmun Rev 21: 103017

Neurath MF (2019) Targeting immune cell circuits and trafficking in inflammatory bowel disease. Nature Immunology 20: 970–979

Neurath MF (2024) Strategies for targeting cytokines in inflammatory bowel disease. Nat Rev Immunol 24: 559–576

Oertel S, Scholich K, Weigert A, Thomas D, Schmetzer J, Trautmann S, Wegner MS, Radeke HH, Filmann N, Brune B et al (2017) Ceramide synthase 2 deficiency aggravates AOM-DSS-induced colitis in mice: role of colon barrier integrity. Cell Mol Life Sci 74: 3039–3055

Pahar B, Lackner AA, Veazey RS (2006) Intestinal double-positive CD4+CD8+ T cells are highly activated memory cells with an increased capacity to produce cytokines. Eur J Immunol 36: 583–592

Parsa R, Assis HC, de Castro TBR, Lima Dos Reis G, Sushil A, Hartweger H, Bilate AM, Mucida D (2026) Tissue-specific clonal selection and differentiation of CD4(+) T cells during infection. Nat Immunol 27: 725–737

Pathan-Chhatbar S, Drechsler C, Richter K, Morath A, Wu W, OuYang B, Xu C, Schamel WW (2020) Direct Regulation of the T Cell Antigen Receptor’s Activity by Cholesterol. Front Cell Dev Biol 8: 615996

Perez-Riverol Y, Bandla C, Kundu DJ, Kamatchinathan S, Bai J, Hewapathirana S, John NS, Prakash A, Walzer M, Wang S et al (2025) The PRIDE database at 20 years: 2025 update. Nucleic Acids Res 53: D543–d553

Rabionet M, Bayerle A, Jennemann R, Heid H, Fuchser J, Marsching C, Porubsky S, Bolenz C, Guillou F, Grone HJ et al (2015) Male meiotic cytokinesis requires ceramide synthase 3-dependent sphingolipids with unique membrane anchors. Hum Mol Genet 24: 4792–4808

Raichur S, Wang ST, Chan PW, Li Y, Ching J, Chaurasia B, Dogra S, Ohman MK, Takeda K, Sugii S et al (2014) CerS2 haploinsufficiency inhibits beta-oxidation and confers susceptibility to diet-induced steatohepatitis and insulin resistance. Cell Metab 20: 687–695

Schieffer D, Naware S, Bakun W, Bamezai AK (2014) Lipid raft-based membrane order is important for antigen-specific clonal expansion of CD4(+) T lymphocytes. BMC Immunol 15: 58

Sedwick CE, Altman A (2002) Ordered Just So: Lipid Rafts and Lymphocyte Function. Science’s STKE 2002: re2-re2

Shi X, Bi Y, Yang W, Guo X, Jiang Y, Wan C, Li L, Bai Y, Guo J, Wang Y et al (2013) Ca2+ regulates T-cell receptor activation by modulating the charge property of lipids. Nature 493: 111–115

Simons K, Ikonen E (1997) Functional rafts in cell membranes. Nature 387: 569–572

Singh S, Loftus EV, Jr., Limketkai BN, Haydek JP, Agrawal M, Scott FI, Ananthakrishnan AN (2024) AGA Living Clinical Practice Guideline on Pharmacological Management of Moderate-to-Severe Ulcerative Colitis. Gastroenterology 167: 1307–1343

Smeltz RB, Chen J, Ehrhardt R, Shevach EM (2002) Role of IFN-gamma in Th1 differentiation: IFN-gamma regulates IL-18R alpha expression by preventing the negative effects of IL-4 and by inducing/maintaining IL-12 receptor beta 2 expression. J Immunol 168: 6165–6172

Stark JM, Tibbitt CA, Coquet JM (2019) The Metabolic Requirements of Th2 Cell Differentiation. Front Immunol 10: 2318

Sunshine H, Iruela-Arispe ML (2017) Membrane lipids and cell signaling. Curr Opin Lipidol 28: 408–413

Tatiya-Aphiradee N, Chatuphonprasert W, Jarukamjorn K (2018) Immune response and inflammatory pathway of ulcerative colitis. J Basic Clin Physiol Pharmacol 30: 1–10

Thangada S, Khanna KM, Blaho VA, Oo ML, Im DS, Guo C, Lefrancois L, Hla T (2010) Cell-surface residence of sphingosine 1-phosphate receptor 1 on lymphocytes determines lymphocyte egress kinetics. J Exp Med 207: 1475–1483

Thelen M, Legler DF (2018) Membrane lipid environment: Potential modulation of chemokine receptor function. Cytokine 109: 72–75

Ungaro R, Mehandru S, Allen PB, Peyrin-Biroulet L, Colombel J-F (2017) Ulcerative colitis. The Lancet 389: 1756–1770

van Eijs MJM, Ter Linde JJM, Baars MJD, Amini M, Lacle MM, Brand EC, Delemarre EM, Drylewicz J, Nierkens S, Verheijden RJ et al (2023) Highly multiplexed spatial analysis identifies tissue-resident memory T cells as drivers of ulcerative and immune checkpoint inhibitor colitis. iScience 26: 107891

Viola A, Schroeder S, Sakakibara Y, Lanzavecchia A (1999) T lymphocyte costimulation mediated by reorganization of membrane microdomains. Science 283: 680–682

Wang R, Fabregat A, Rios D, Ovelleiro D, Foster JM, Cote RG, Griss J, Csordas A, Perez-Riverol Y, Reisinger F et al (2012) PRIDE Inspector: a tool to visualize and validate MS proteomics data. Nat Biotechnol 30: 135–137

Xavier RJ, Podolsky DK (2007) Unravelling the pathogenesis of inflammatory bowel disease. Nature 448: 427–434

Xiong Y, Piao W, Brinkman CC, Li L, Kulinski JM, Olivera A, Cartier A, Hla T, Hippen KL, Blazar BR et al (2019) CD4 T cell sphingosine 1-phosphate receptor (S1PR)1 and S1PR4 and endothelial S1PR2 regulate afferent lymphatic migration. Sci Immunol 4

Yagi R, Zhu J, Paul WE (2011) An updated view on transcription factor GATA3-mediated regulation of Th1 and Th2 cell differentiation. Int Immunol 23: 415–420

